# Intrinsic Curiosity Overrides the Instinct to Avoid Harm

**DOI:** 10.64898/2026.12.15.774416

**Authors:** Bo Zhang, Emily Towner, Cady H. Ngo, Dean Mobbs

## Abstract

Many of humanity’s greatest accomplishments have emerged from individuals willing to risk life and limb to simply satisfy their curiosity. Here, we use ambiguous clickbait stimuli to probe the boundaries of curiosity, demonstrating that participants were willing to pursue information despite increased risks of tarantula bites, financial costs, and electric shocks. This willingness persisted even when participants judged the information to have little utility, reported minimal influence from others’ interests, and experienced heightened self-induced anxiety. Functional magnetic resonance imaging analyses and a transformer model converged on the key role of the orbitofrontal cortex, showing that strengthening inhibitory inputs to the amygdala and dorsomedial prefrontal cortex favored information seeking. These results suggest that humans possess a powerful yet paradoxical drive to approach harm to satisfy their need to know.

---

Leonardo da Vinci once recounted the surprising discovery of a large cavern during a childhood hike in the Tuscan countryside. As he contemplated entering the cave, he experienced two contradictory emotions: fear of entering the forbidding darkness and an intense desire to discover what marvelous things might lie inside. Da Vinci’s sentiment captures a conundrum that humans, and other species, often face: the conflict between the incessant drive to know and the risks taken to alleviate the lingering discomfort of unfulfilled curiosity. In most species, curiosity-driven information gathering confers a survival advantage by increasing knowledge and promoting long-term survival^1,2^. While the original function of curiosity may be to increase exploration and reduce uncertainty^3,4^, in humans, it appears to have evolved into a powerful drive that exerts considerable influence over our pursuits and can compel us to take risks even when the information has no direct survival or instrumental value.

This perplexing feature of human curiosity raises the question of whether the desire to know can outweigh the motivation to avoid harm. If so, why, and does doing so serve any useful purpose? According to the information-gap model, awareness of missing knowledge generates a motivational state that encourages people to close the gap^5^. Several theoretical accounts elaborate on this model. Drive theories propose that curiosity motivates information seeking through the anticipated reward of closing a knowledge gap, the desire to relieve the discomfort of uncertainty, or both^6,7^. Social utility provides another potential explanation, whereby information has social value or contributes to shared reality^8,9^. Regret-based theories, meanwhile, emphasize the anticipated regret of never knowing^7^. These theories explain how curiosity exerts a powerful influence on our pursuit of information by describing the drives, emotions, and anticipated outcomes associated with curiosity. However, they do not consider why people might persist in seeking information they would be better off avoiding, including when it has no direct survival or instrumental value.

One explanation for the risks taken to acquire information goes beyond these individual drives and involves a potential hijacking of our information-seeking system^10–13^. Although this exaggerated drive is also observed in other species^14^, theorists have suggested that a unique feature of human intelligence emerged from an expansion of information-processing capacity^15^. This raises the possibility that a strong drive to seek information may have been advantageous for building richer internal models of the world, which, in most cases, provide some survival benefit. In the modern world, this account may help explain the maladaptive pursuit of inconsequential information, the appeal of clickbait, and the persistence of doomscrolling on social media. Readers’ decisions to click on news articles depend, in part, on how much their titles leave unanswered^16,17^. An intrinsic drive hypothesis would predict that the amplified appeal of clickbait statements could lead people to take unnecessary risks. When obtaining information entails danger, this motivation competes directly with the motivation to avoid harm^18,19^.

If clickbait makes an answer worth seeking despite the risk of harm, how does the brain weigh the value of knowing and the anticipated regret of never knowing against the danger of finding out? Prior work has linked curiosity and information value to the ventromedial prefrontal cortex (vmPFC) and striatum^6,20,21^, and threat processing to the insula, amygdala, and dorsomedial prefrontal cortex (dmPFC)^22–24^. The decision to satisfy our curiosity may therefore depend on how the brain integrates these signals. The orbitofrontal cortex (OFC) is a candidate for mediating this trade-off. In macaques and mice, OFC neurons encode information value^25,26^, and respond to both rewarding and aversive outcomes^27^. In humans, the OFC underlies reward–punishment conflict^28^, represents changes in emotional states^29^, and plays a key role in the experience of regret^30,31^. We therefore asked how the OFC weighs the drive to know and the prospect of regret against the risk of an aversive outcome during choice.

In this study, we used brief, ambiguous clickbait statements that hinted at trivia facts without revealing information that can be used to find the answers via other means (Fig. 1). Participants first rated their interest in each statement, providing an item-specific measure of curiosity. In the main task, participants chose whether to reveal each fact and risk an aversive outcome or forgo the information. This format creates an information gap while limiting the information available before choice^32–34^. Extending prior work on curiosity and the risk of electric shock^35^, we applied the same approach across three types of threat involving tarantula exposure, monetary loss, and electric shocks. This design allowed us to test whether personally rated interest sustains information seeking across distinct forms of threat. We related these choices to self-reported fear and regret, as well as to questionnaire measures of curiosity, supernormality, and anxiety. We finally used fMRI to identify the brain networks involved in the motivations to know and to avoid harm, and trained a Transformer model to link interactions among these networks to participants’ choices.

**Fig. 1.**
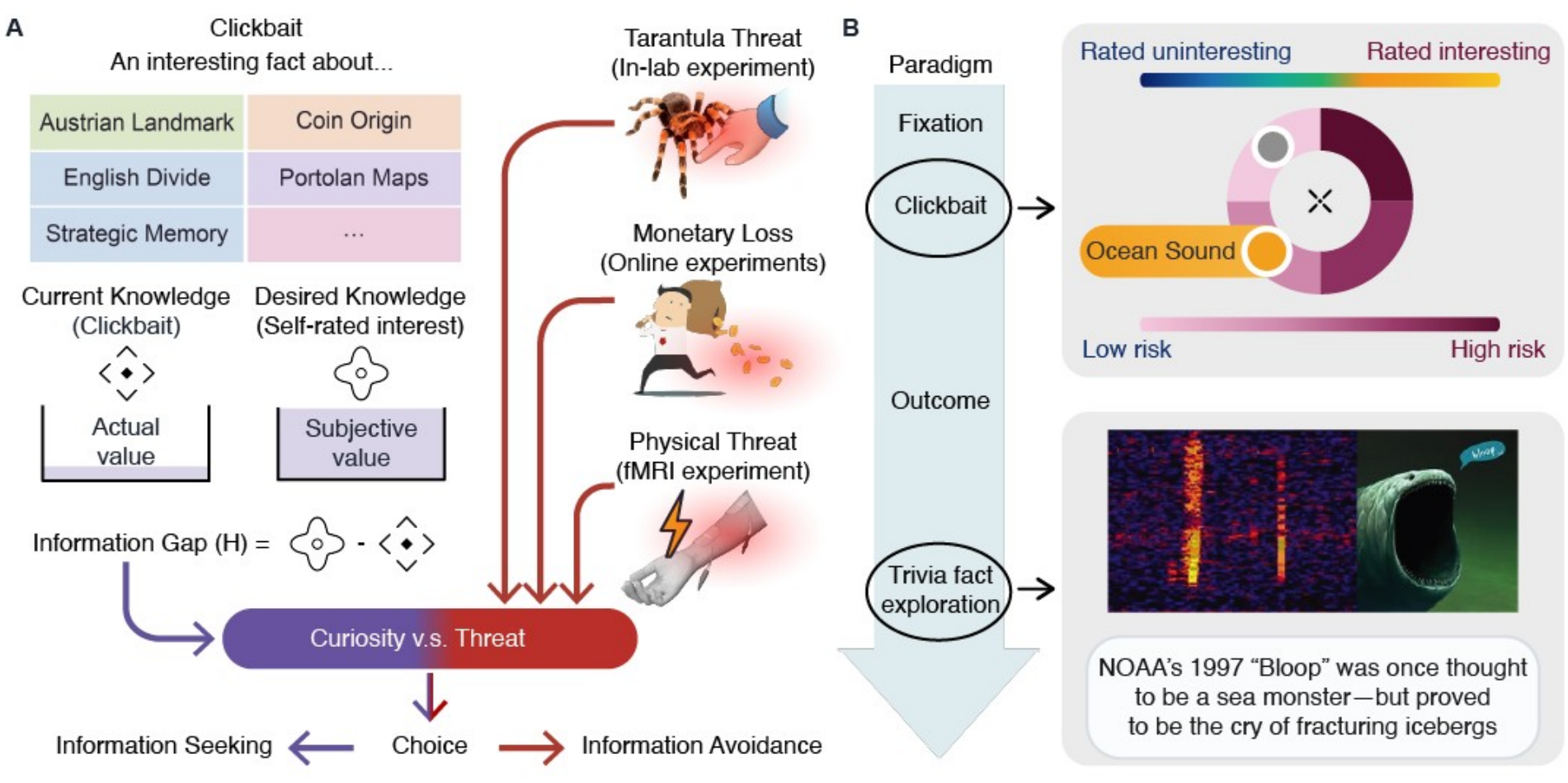
Curiosity-driven information seeking under threat. (A) An intriguing cue hints at an underlying trivia fact, creating an opportunity to obtain desired information at an aversive cost. Self-rated interest reflects participants’ desire to learn withheld information (see methods for details). (B) Participants chose whether to reveal a trivia fact under tarantula threat, monetary risk or electrical shock threat. The online and fMRI tasks additionally display an independently obtained other-interest cue (orange); purple indicates threat. The tarantula task used participants’ own interest ratings without any social information.

## Results

### Curiosity supports approach despite tarantula fear

We tested whether participants would approach a tarantula for information (Fig. 2A–D). On each trial, participants rated how much they wanted to know the answer to a clickbait cue. A “trivia” choice required retrieving a ball from a threat box (different probability of containing a live tarantula, Fig. 2A) to reveal the trivia fact, whereas a “skip” choice required retrieval from the safe box (containing no tarantula) and forfeited the answer. Participants rated fear before ball retrieval, interest after viewing the trivia fact, and regret after skipping. Want-to-know ratings were positively associated with pre-task clickbait interest (Fig. 2E; *t*(31) = 25.34, *P* < 0.001, *d* = 4.48) and regret after skipping (Fig. 2F; *t*(28) = 5.85, *P* < 0.001, *d* = 1.09). On trivia trials, fear increased with threat probability and pre-task interest (Fig. 2G, H; *t*(29) = 9.94 and 3.09, *P* < 0.001 and *P* = 0.004, *d* = 1.81 and 0.56, respectively). These findings suggest that pursuing desired information coexisted with greater fear, while forgoing it carried the cost of regret. Trivia choice increased with self-rated interest and decreased with threat (Fig. 2I; *t*(31) = 7.79 and −8.00, respectively; *P* < 0.001; *d* = 1.38 and −1.41). Repeated-measures ANOVA confirmed these main effects (curiosity: *F*(2, 62) = 41.25, *P* < 0.001, partial *η*^2^ = 0.57; threat: *F*(2, 62) = 39.80, *P* < 0.001, partial *η*^2^ = 0.56), with no significant interaction (Fig. 2J; *F*(4, 124) = 2.29, *P* = 0.063, partial *η*^2^ = 0.07). The curiosity effect persisted at the highest threat level (*F*(2, 62) = 15.86, *P* < 0.001, partial *η*^2^ = 0.34). At the highest curiosity and threat levels, participants chose the trivia on 68.8% of trials, exceeding 50% chance (*t*(31) = 2.67, *P* = 0.012, *d* = 0.47). Logistic regression confirmed the opposing associations of curiosity and threat with choice (Fig. 2K; *t*(31) = 7.19 and −4.99, respectively; *P* < 0.001). The threat effect was also reflected in retrieval time, measured from hand entry to withdrawal. Retrieval was slower under threat than under safety (Fig. 2L; *t*(31) = −5.91, *P* < 0.001, *d* = 1.04). This suggests that participants remained sensitive to danger.

**Fig. 2.**
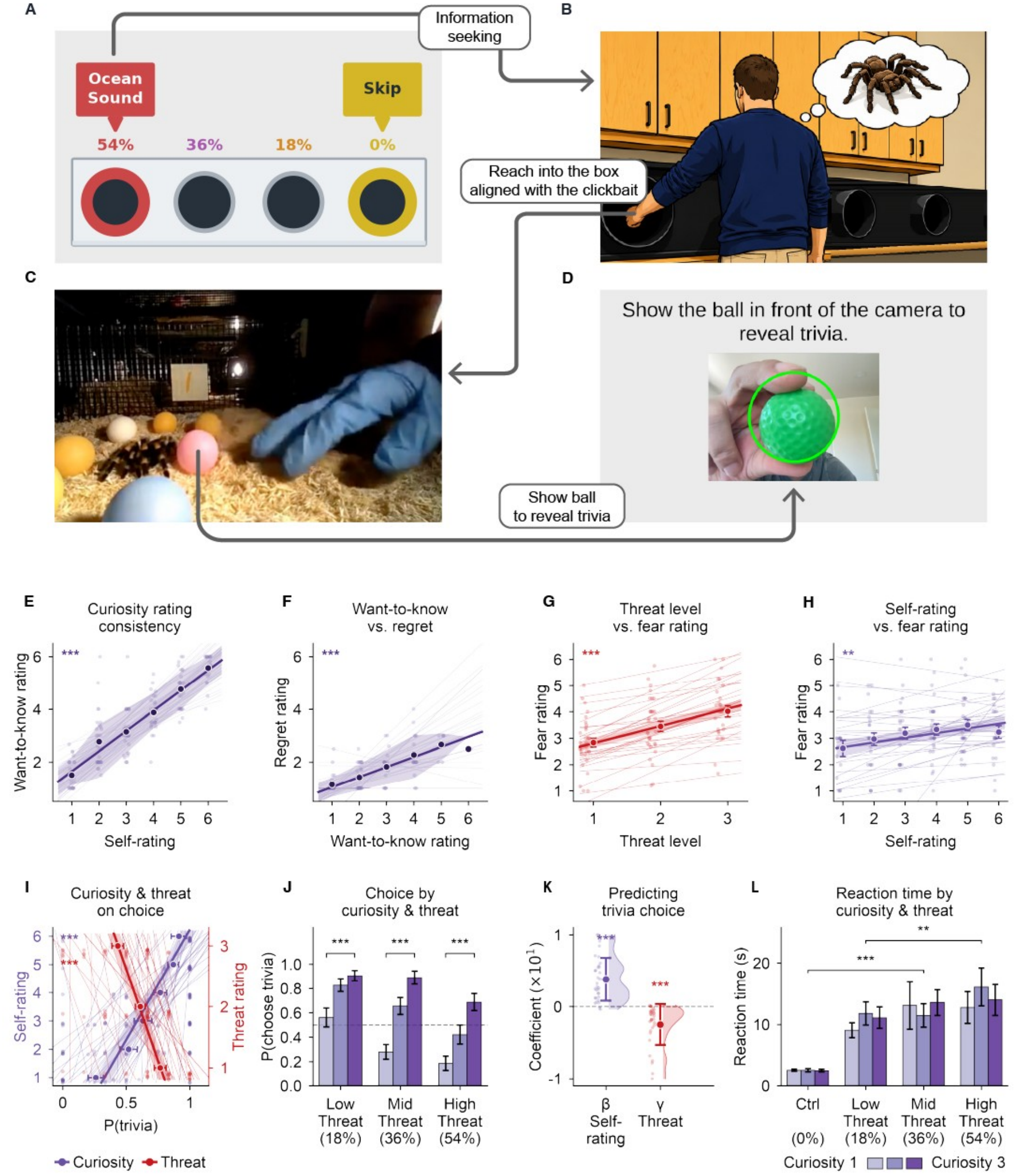
Curiosity promotes approach to seek information despite tarantula fear. (A) Participants chose a clickbait statement or a skip option aligned with a box entrance. Labels of 0%, 18%, 36% and 54% indicate the probability of tarantula presence. (B) Participants reached into a selected box, (C) retrieved a ball, and (D) presented it to reveal the answer. (E) Want-to-know ratings increased with pre-task self-rated interest. (F) Regret after skipping increased with want-to-know ratings. (G & H) Fear on trivia trials increased with threat and self-rated interest. (I) Trivia choices increased with self-rated interest and decreased with threat. (J–K) ANOVA and logistic regression confirmed positive effects of curiosity and negative effects of threat on *P*(trivia). (L) Hand-in-box duration was greater under threat than under safety and varied across threat levels. Error bars indicate SEM. Light-to-dark purple denotes increasing curiosity; red denotes threat. \**P* < 0.05, \*\**P* < 0.01, \*\*\**P* < 0.001; n.s., not significant.

We next extended the task to monetary threat in two online experiments. In the information-seeking task, participants chose between a clickbait cue and a skip option (Fig. S2). In the information-selection task, they chose between two clickbait cues, allowing us to test whether they preferred more interesting information when skipping was unavailable. In both experiments, others’ interest, defined as average interest ratings from an independent sample, was indicated by the background color of each clickbait cue and used to test others’ influence on participants’ choice. Participants’ pre-task interest ratings were positively associated with others’ interest (Figs. S3A and S4A, *P* < 0.001) and the post-trivia interest rating (Figs. S3B and S4B, *P* ≤ 0.004).

### Self-rated interest predicts information seeking under monetary threat

The online information-seeking experiment replicated the positive effect of self-rated interest and the negative effect of threat on trivia choice (Fig. 3A, *t*(484) = 16.57 and *t*(485) = −12.43, respectively, *P* < 0.001; Fig. 3B, *F*(1, 475) = 332.33 and 144.80, respectively, *P* < 0.001, partial *η*^2^ = 0.41 and 0.23). An additional interaction emerged (*F*(1, 475) = 17.34, *P* < 0.001, partial *η*^2^ = 0.04), indicating that the difference in trivia choice between high and low self-rated interest was larger under high threat (65.8% versus 46.6%) than under low threat (84.9% versus 70.6%).

**Fig. 3.**
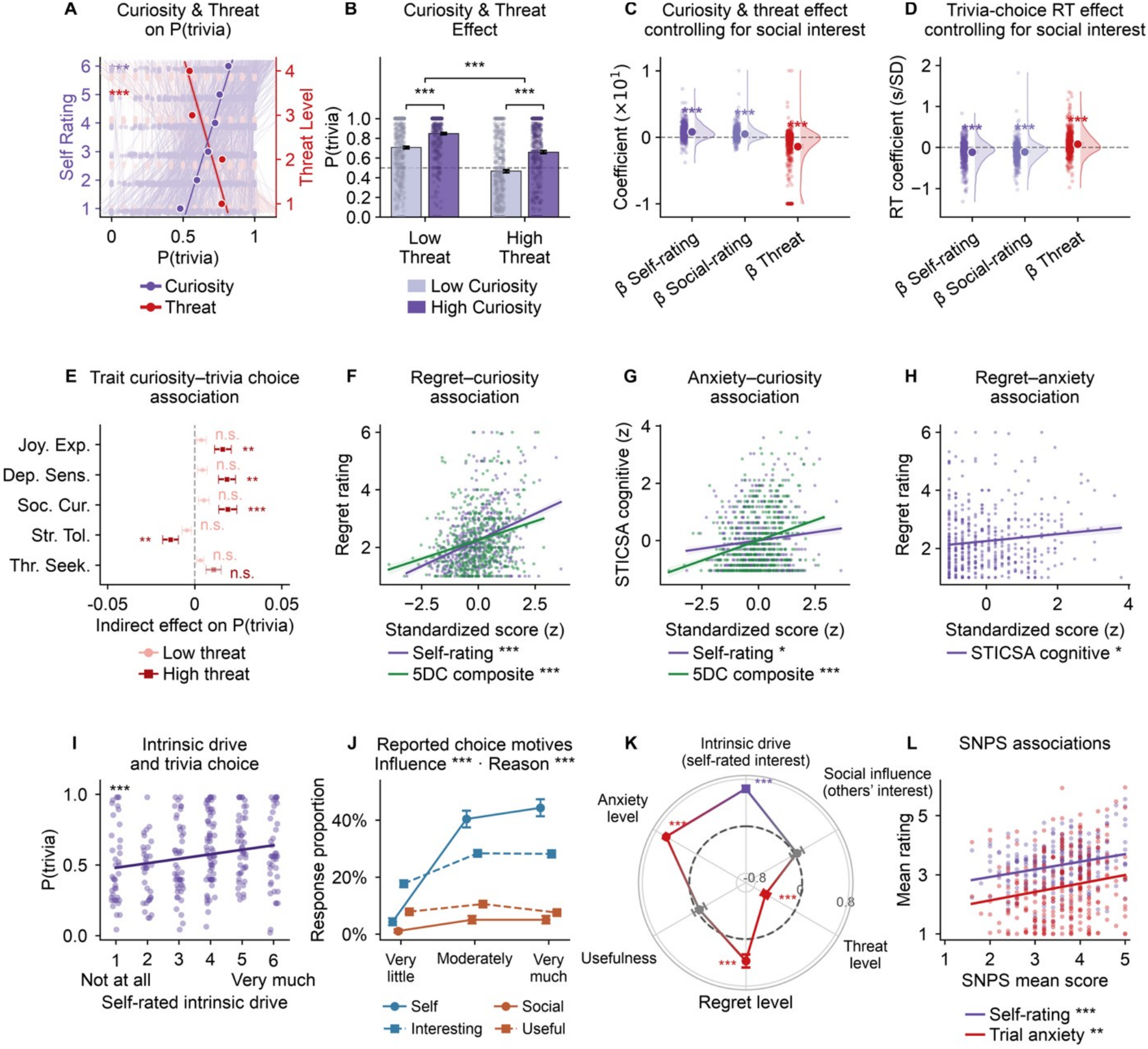
Curiosity predicts information seeking under monetary threat. (A) Trivia choice rose with self-rated interest and fell with threat. (B) Trivia choice was more frequent for high than for low self-rated interest at both threat levels, with a larger difference under high threat. (C) Self-rated and others’ interest predicted more trivia choices, and threat predicted fewer. (D) Higher ratings predicted faster trivia choices, and threat predicted slower choices. (E) Curiosity traits showed indirect associations with choice through self-rated interest under high threat. (F, G) Regret after skipping (F) and cognitive anxiety (G) correlated positively with self-rated interest and trait curiosity. (H) Regret rose with cognitive anxiety. (I–L) Online validation (n = 280). (I) Stronger intrinsic drive predicted more trivia choices. (J) Participants more often cited their own interest than others’ interest, and interest than usefulness. (K) Mixed-effects logistic GLM coefficients for trivia choice were positive for interest, anxiety and regret and negative for threat. Dashed circle, *β* = 0. (L) Supernormal Pleasure Scale (SNPS) scores, reflecting anticipated pleasure from supernormal stimuli, correlated positively with self-rated interest and trial-level anxiety. Error bars indicate standard errors. \**P* < 0.05, \*\**P* < 0.01, \*\*\**P* < 0.001. n.s., not significant.

In logistic regression, self-rated interest remained positively associated with trivia choice after controlling for others’ interest and threat (Fig. 3C; self-rated interest: *t*(485) = 16.01, *P* < 0.001, *d* = 0.73; others’ interest: *t*(485) = 10.79, *P* < 0.001, *d* = 0.49), whereas threat was negatively associated with trivia choice (*t*(485) = −10.12, *P* < 0.001, *d* = −0.46). On trivia trials, higher self-rated interest and others’ interest were associated with faster responses, whereas greater threat was associated with slower responses (Fig. 3D; *t*(485) = −9.32, −9.56 and 6.42, respectively; *P* < 0.001). Among nine candidate models, the model containing self-rated interest and threat exhibited the lowest Bayesian information criterion (BIC). Adding others’ interest improved in-sample fit but increased BIC (Fig. S6).

In the information-selection task, the effects of self-rated interest, others’ interest, and threat were consistent with those observed in the preceding experiments (Fig. S4F). Additionally, we selected trials with both options identical on others’ interest and compared choices under low (levels 1–3) and high (levels 4–6) self-rated interest (Fig. S7). The ANOVA showed a significant main effect of self-rated interest (*F*(1, 137) = 4.70, *P* = 0.032, partial *η*^2^ = 0.033). Neither the main effect of others’ interest (*F*(3, 411) = 2.45, *P* = 0.063, partial *η*^2^ = 0.018) nor the interaction (*F*(3, 411) = 0.29, *P* = 0.830, partial *η*^2^ = 0.002) was significant.

### Trait curiosity relates to information seeking, regret and anxiety

To examine the intrinsic basis of information seeking, we assessed trait curiosity using the Five-Dimensional Curiosity Scale (5DC) in the online information-seeking experiment (*n* = 486). Mean self-rated interest correlated with all five dimensions, positively with joyous exploration, deprivation sensitivity, social curiosity and thrill seeking, and negatively with stress tolerance (*r* = −0.193 to 0.238, Bonferroni-corrected *P* < 0.05). Under high threat, joyous exploration, deprivation sensitivity, social curiosity and stress tolerance showed significant indirect associations with trivia choice through self-rated interest (Fig. 3E, Bonferroni-corrected *P* ≤ 0.003). None survived correction under low threat (*P* > 0.05).

Within participants, regret after skipping increased with pre-task interest (Fig. S3C, *t*(370) = 9.77, *P* < 0.001, *d* = 0.51). Across participants, regret correlated with mean self-rated interest and the 5DC composite (Fig. 3F, *r* = 0.354 and 0.253, respectively, Bonferroni-corrected *P* < 0.001). Consistent with the tarantula findings, forgoing more desired information was associated with greater regret.

Trait anxiety correlated positively with mean self-rated interest and trait curiosity (Fig. 3G, *r* = 0.114 and 0.282, respectively, Bonferroni-corrected *P* = 0.046 and *P* < 0.001), and with regret after skipping (Fig. 3H, *r* = 0.117, Bonferroni-corrected *P* = 0.019). Thus, greater curiosity and regret coexisted with greater emotional discomfort.

### Self-reported motives for information seeking

An online validation experiment (*n* = 280) additionally measured trial-level post-choice anxiety and interest/usefulness ratings, post-task intrinsic drive and perceived social influence, and Supernormal Pleasure Scale (SNPS) scores.

Post-task intrinsic drive to satisfy curiosity correlated positively with *P*(trivia) (Fig. 3I; *r* = 0.205, *P* < 0.001). Participants more often attributed their choices to their own interest than to others’ ratings (88.9% versus 11.1%; Fig. 3J; *t*(279) = 20.72, *P* < 0.001). On trivia trials, “not useful but interesting to me” was reported more often than “not interesting but useful to me” (74.1% versus 25.9%; Fig. 3J; paired *t*(279) = 16.61, *P* < 0.001). Across trivia and skip trials, self-rated interest correlated positively with post-choice anxiety (*r* = 0.112; *t*(263) = 8.11, *P* < 0.001).

In a mixed-effects logistic model, self-rated interest (*β* = 0.639, SE = 0.051), anxiety (*β* = 0.605, SE = 0.035) and regret (*β* = 0.372, SE = 0.111) were positively associated with trivia choice, whereas threat was negatively associated with trivia choice (*β* = −0.569, SE = 0.068; *P* < 0.001; Fig. 3K). Perceived social influence and usefulness ratings were not significantly associated with choice (*P* = 0.685 and 0.674, respectively).

SNPS scores correlated positively with self-rated interest (*r* = 0.256, *P* < 0.001) and post-choice anxiety (*r* = 0.190, *P* = 0.006; Fig. 3L), with no significant association with regret (*P* > 0.05).

Together, these findings support intrinsic interest as a motive for information seeking under threat. Across participants, the positive SNPS–interest association provided converging evidence for this intrinsic drive. Greater interest was also associated with greater regret after skipping, suggesting that the desire to know persisted after information was forgone.

### Curiosity persists under electrical-shock threat

The fMRI sample reproduced the opposing effects of self-rated interest and threat on trivia choice (Fig. S5C & D; *t*(29) = 7.27 and −3.70, respectively; *P* < 0.001). Self-rated interest remained positively associated with choice after controlling for others’ interest and threat (Fig. S5F; *t*(25) = 10.79, *P* < 0.001, *d* = 2.12). This behavioral convergence provided the basis for examining neural representations of the competing motivations.

### Neural representations and networks underlying curiosity–threat competition

We used searchlight-based representational similarity analysis (RSA) to examine how the brain represents curiosity and threat during information seeking. Effect maps were assessed using cluster-based permutation tests with an initial threshold of *P* < 0.01 and a corrected threshold of *P* < 0.05. In the localizers, curiosity-related pattern similarity was identified in the vmPFC and OFC, whereas threat-related similarity involved the amygdala, insula, hippocampus, putamen, subgenual anterior cingulate cortex (sgACC) and OFC (Fig. S8).

During decision making, we modeled pattern similarity using self-rated interest, threat and their interaction, controlling for others’ interest and trivia choice. Curiosity-related similarity was identified in the vmPFC, and threat-related similarity in the dmPFC, dorsal anterior cingulate cortex (dACC), insula and putamen (Fig. 4A, B). These findings align with evidence linking the vmPFC to information valuation^21^ and medial frontal, insular and striatal regions to threat processing^22,36^. The interaction peaked in the posterior OFC (pOFC) and extended into the medial OFC (Fig. 4C), consistent with the OFC’s sensitivity to both curiosity and threat in the localizers.

**Fig. 4.**
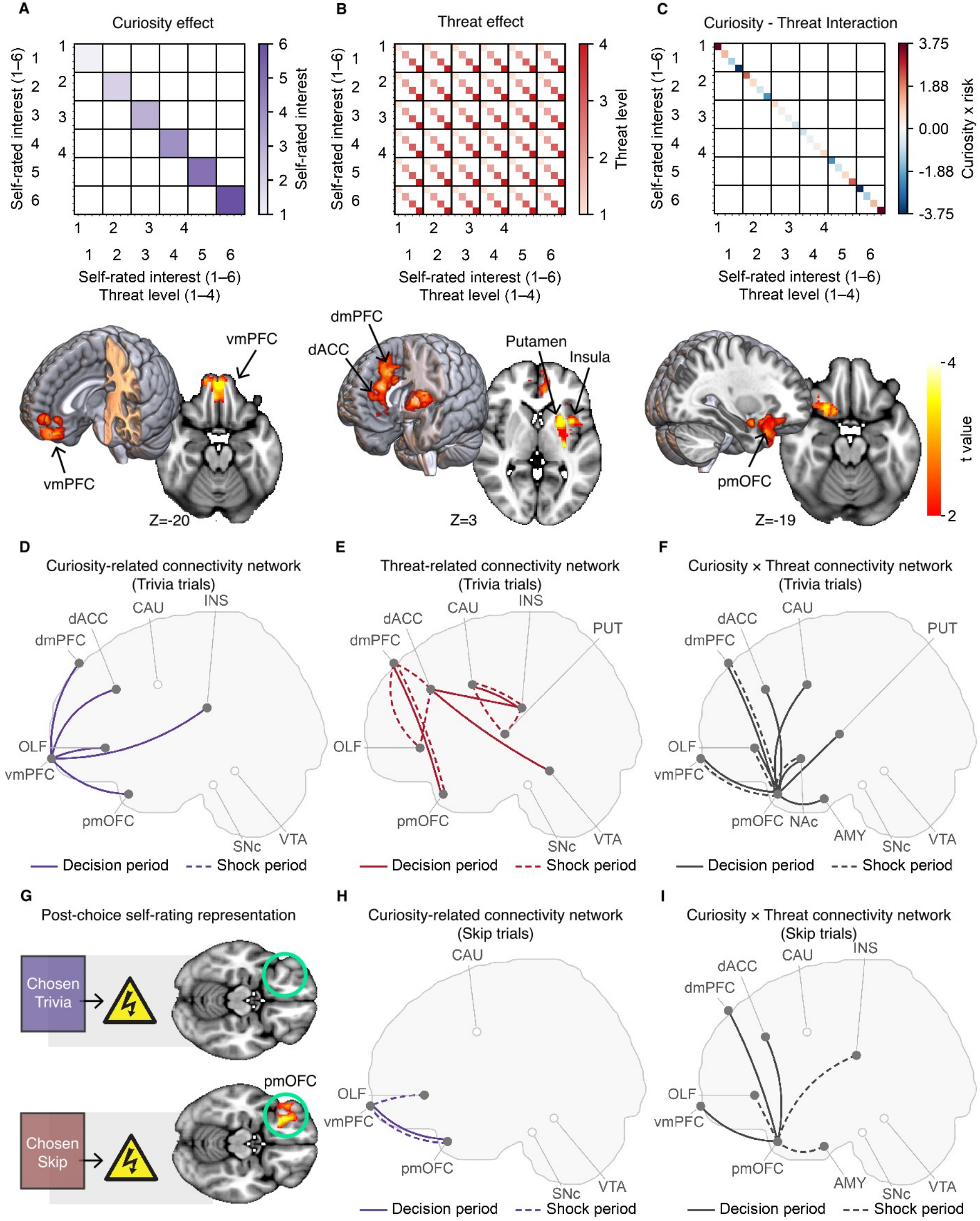
Representations of curiosity and threat. (A–C) Similarity models and decision-period searchlight RSA results for self-rated interest (A), threat (B), and their interaction (C). Curiosity-related effects were observed in the vmPFC, threat-related effects in the dmPFC, dACC, insula, and putamen, and interaction effects in the pmOFC. (D–F) Representational connectivity on trivia trials, estimated from across-participant Pearson correlations of regional RSA coefficients for curiosity (D), threat (E), and their interaction (F). (G) Curiosity-related searchlight RSA effects during the shock period on trivia and skip trials. (H and I) Representational connectivity on skip trials for curiosity (H) and the curiosity × threat interaction (I). Solid lines indicate decision-period connections, and dashed lines indicate shock-period connections. The networks show significant positive correlations. Two-sided Pearson tests were Bonferroni-corrected across 120 ROI pairs separately for each period, effect, and choice type. The pmOFC ROI combines the medial and posterior OFC.

To describe the direction of the interaction, we compared mean pattern similarity across low and high levels of curiosity and threat in the medial–posterior OFC cluster identified in Fig. 4C (pmOFC), using trial pairs matched on both factors. A repeated-measures ANOVA reproduced a curiosity × threat interaction (Fig. S9; *F*(1, 29) = 6.44, *P* = 0.017, partial *η*² = 0.182). Pattern similarity increased with curiosity under high threat (*t*(29) = 3.42, *P* = 0.002, *d* = 0.62) and with threat under high curiosity (*t*(29) = 3.51, *P* = 0.0015, *d* = 0.64). Neither simple effect was significant when the other factor was low (*P* > 0.47).

We next examined whether curiosity-related OFC representations persisted after forgoing information. Behaviorally, regret after skipping increased with self-rated interest (Fig. S3C), and prior work implicates the OFC in regret^30,31^. We estimated trial-wise multivoxel patterns during the post-choice shock period, controlling for shock delivery and threat probability. The shock screen was visually identical across trivia and skip trials. Similarity in a right pmOFC cluster significantly tracked self-rated interest on skip trials (Fig. 4G). The corresponding effect was nonsignificant on trivia trials (*P* > 0.05), suggesting that curiosity-related representations persisted after information was forgone.

To examine how these representations are related across regions, we correlated regional RSA coefficients across participants for curiosity, threat and their interaction, separately for decision and post-choice shock periods and for trivia and skip trials. Significance was assessed at *P* < 0.05, Bonferroni-corrected across 120 ROI pairs within each period and trial type.

On trivia trials, curiosity and threat coefficients covaried positively between the pmOFC and vmPFC and between the pmOFC and dmPFC, respectively (Fig. 4D-E). Interaction coefficients linked the pmOFC to the amygdala during decision making but not during the shock period (Fig. 4F). In addition, the pmOFC covaried positively with the dorsal striatum (caudate and putamen) during decision making and with the ventral striatum (olfactory cortex and NAc) during both periods. These associations linked the pmOFC to both curiosity- and threat-related representations identified by RSA and to the amygdala when choosing trivia.

On skip trials, curiosity coefficients covaried positively between the pmOFC and vmPFC during both periods (Fig. 4H), complementing the post-choice curiosity representation in the pmOFC. Interaction coefficients linked the pmOFC to the vmPFC and dmPFC/dACC during decision making (Fig. 4I), as on trivia trials (Fig. 4F), and to the olfactory cortex, insula and amygdala during the shock period. These post-choice associations involved regions previously implicated in regret and forgone-outcome evaluation, including the OFC and ventral striatum^37^, anterior insula^38^ and amygdala^39^, consistent with the emotional cost of leaving curiosity unresolved. Together, the representational and network findings motivated us to examine how directed interactions within this network relate to information-seeking choices.

### Transformer-based analysis of directed network dynamics

We next used a Transformer model^40^ to test whether activity across the network identified by RSA predicted participants’ trivia choices and how those predictions depended on directed regional interactions (Fig. S11). The model took BOLD time series from 19,880 voxels across 18 anatomical ROIs as input and predicted trivia choice, self-rated interest, threat, and others’ interest. For each receiving ROI, the model computed a weighted sum of features from the source ROIs, with each attention weight determined by the similarity between the receiving ROI’s query and the source ROI’s key. This gave us a separate weight for each direction between a pair of regions. We varied the attention weights based on those observed across participants and recomputed the model’s predicted trivia-choice probabilities. The model’s predictive performance was assessed using 30-fold leave-one-participant-out cross-validation, with training on 29 participants and testing on the held-out participant in each fold.

Observed and model-predicted trivia choice increased with curiosity and decreased with threat (observed, Fig. 5A: *F*(1, 29) = 40.27 and 13.25, *P* < 0.001 and *P* = 0.001, respectively; predicted, Fig. 5B: *F*(1, 29) = 26.88 and 4.52, *P* < 0.001 and *P* = 0.042, respectively). Neither observed nor predicted choices showed a significant curiosity × threat interaction (*P* = 0.994 and 0.214, respectively). Choice accuracy exceeded permutation chance (Fig. 5C; accuracy = 0.839; chance = 0.643; *t*(29) = 7.98, *P* < 0.001, *d* = 1.46), and AUC exceeded 0.5 (AUC = 0.926; *t*(25) = 30.60, *P* < 0.001, *d* = 6.00). Predicted self-rated interest and threat levels correlated positively with observed values across trials (Fig. 5D; mean *r* = 0.166 and 0.089; *t*(29) = 6.53 and 5.38, respectively, *P* < 0.001; *d* = 1.19 and 0.98). These results supported that the model generalized choice predictions to unseen participants.

**Fig. 5.**
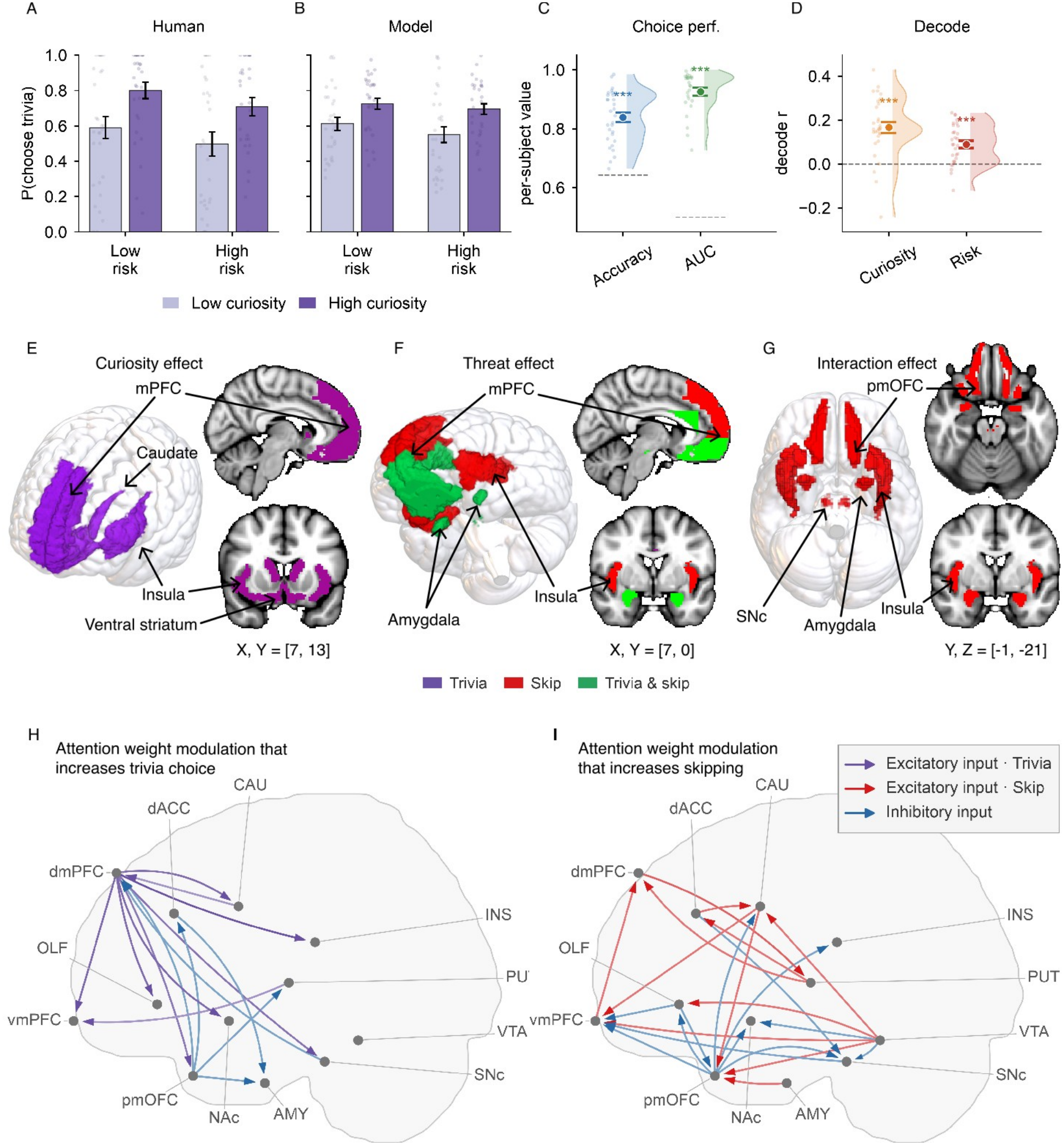
Transformer-based analysis of network dynamics. (A & B) Observed and model-predicted trivia-choice proportions. (C) Choice-decoding accuracy relative to permutation chance and AUC relative to 0.5. (D) Within-participant correlations between actual and predicted self-rated interest and threat. Dots indicate participants; error bars indicate SEM. (E–G) Model-derived activity associated with curiosity (E), threat (F) and their interaction (G) on trivia and skip trials. (H & I) Directed attention connections for which increasing attention strength increased the probability of choosing trivia (H) or skip (I). Arrows indicate the direction of the attention-weighted Value update, from the Value sender to the Query receiver. Purple and red arrows indicate excitatory inputs in the trivia- and skip-promoting networks, respectively; blue arrows indicate inhibitory inputs. Excitatory and inhibitory inputs are defined by the positive and negative signs of the attention-weighted Value updates, respectively. \**P* < 0.05, \*\**P* < 0.01, \*\*\**P* < 0.001.

Next, we examined model-derived regional signals for curiosity, threat, and their interaction, separately for trivia and skip trials. Significance was assessed using a sign-flip permutation with an initial threshold at *P* < 0.01 and a corrected threshold at *P* < 0.05. On trivia trials, curiosity-related signals were identified in the vmPFC, dmPFC, ventral (olfactory) and dorsal (caudate) striatum, and insula (Fig. 5E). Threat-related signals were identified in the amygdala and dACC across both trial types (Fig. 5F), and in the dmPFC and insula only on skip trials. The pmOFC showed a significant curiosity × threat interaction signal only on skip trials (Fig. 5G).

To examine how directed interactions affected predicted choices, we varied each attention connection and recomputed trivia-choice probabilities. Excitatory and inhibitory inputs were defined by the positive and negative signs of the mean attention-weighted Value update, respectively, averaged across attention heads, Value features, trials and participants. These labels describe the signs of model updates, and carry no physiological interpretation. For each participant and connection, a GLM estimated the association between attention strength and predicted trivia choice, controlling for self-rated interest, threat and their interaction.

Strengthening inhibitory model inputs from the pmOFC to the amygdala, dmPFC, dACC and putamen increased predicted trivia-choice probability (Fig. 5H; *t*(29) = 6.51, 6.91, 5.18 and 8.85; *P* < 0.001, *P* < 0.001, *P* = 0.0032 and *P* < 0.001, respectively). Strengthening excitatory inputs from the dmPFC to the vmPFC and ventral striatum (olfactory cortex and nucleus accumbens) also favored trivia choice (*t*(29) = 6.53, 6.77 and 7.57, respectively; all *P* < 0.001), as did the dmPFC-to-insula input (*t*(29) = 7.34, *P* < 0.001).

Strengthening excitatory inputs from the vmPFC and putamen to the dmPFC increased predicted skipping (Fig. 5I; *t*(29) = −4.61 and −7.98; *P* = 0.0158 and *P* < 0.001, respectively). Strengthening inhibitory pmOFC inputs to the vmPFC, striatum (olfactory cortex, nucleus accumbens and caudate), insula and substantia nigra pars compacta also favored skipping (*t*(29) = −13.55 to −9.73; all *P* < 0.001). Thus, OFC inputs had target-dependent effects on predicted choice, while dmPFC-to-vmPFC and vmPFC-to-dmPFC interactions favored seeking and skipping, respectively. The full set of significant directed connections is shown in Fig. S10.

## Discussion

Curiosity has arguably evolved as an adaptation to navigating a world of uncertainty^41,42^. By pushing us to seek information, curiosity allows us to build rich internal models that represent the complexity of the external world. In humans, who inhabit a wider range of environments than other species, curiosity may be so exaggerated that it competes with the drive to avoid danger. Our work supports these ideas by showing that across three forms of threat (Fig. 1), people remained willing to accept aversive consequences to satisfy their need to know. Participants sought answers more often when they were more curious despite gaining no instrumental benefit from learning them, seemed little swayed by others’ opinions and attributed their choices mainly to their own interest, and felt greater regret after skipping answers they especially wanted to know. Both RSA and Transformer models consistently implicated the vmPFC and ventral striatum in signaling curiosity, the dmPFC in signaling threat, and the OFC in mediating the trade-off between seeking information and avoiding harm.

Interestingly, curiosity and anxiety were positively related in our study. People chose to pursue the answers, even though they knew it would cause anxiety; trial-level analyses showed that both self-rated interest and anxiety were positively associated with information seeking. Further, this was indirectly supported by the curiosity questionnaire results, which showed a positive correlation between trait curiosity and trait anxiety. These results fit with recent findings on morbid curiosity, or the seemingly paradoxical drive to approach aversive stimuli^43^. This drive might have evolved to resolve ambiguity about survival-relevant stimuli, fostering a cautious approach rather than reflexive escape. This account could help explain the link between anxiety and curiosity by suggesting that more anxious individuals may be especially motivated to resolve uncertainty^44^, even in the face of potential threats. This accords with findings that anxiety can selectively increase information seeking following large environmental changes^44^. A choice that sacrifices safety can therefore be understandable in terms of multiple subjective motives, without being optimal for physical or financial welfare. Another interesting perspective is that anticipated regret may be a driving factor in taking risks^31^. Therefore, forgoing a desired answer may also carry an emotional cost.

Beyond negative emotions, curiosity is robustly associated with reward, with the information-as-reward hypothesis suggesting that information guides choices in systematic ways^45^. A supernormal stimulus is an exaggerated version of a naturally occurring stimulus that elicits a stronger response, for example by activating reward systems more strongly than the cues those systems evolved to respond to^46,47^. In the modern digital world, clickbait might function as supernormal stimuli, preying and profiting on our drive to know. We made an intriguing connection between variation in supernormal drives, as measured via the SNPS questionnaire^47^, and interest in clickbait prompts. Although more work is needed, these findings suggest that curiosity may be one such drive that supernormal stimuli can amplify. Clickbait statements may tap into this intrinsic motivation by making a gap in knowledge salient while purposefully withholding the answer^5^.

These findings suggest that risky information seeking reflects competition among the intrinsic value of knowing, the cost of harm, and the discomfort of leaving curiosity unresolved. The OFC, which has been implicated in the arbitration of approach-avoidance decisions^28^, may evaluate the value of knowing alongside the potential cost of never knowing. Consistent with this proposed role, OFC inputs had target-dependent effects in our model, with stronger inhibitory input from the pmOFC to the dmPFC/dACC favoring information seeking and stronger inhibitory OFC input to the vmPFC favoring skipping. In contrast, the opponent pattern between dmPFC and vmPFC may help explain how the balance between approach and avoidance tips toward one choice. Schlund et al. found that dACC/dmPFC activity peaked, and vmPFC activity dipped near the point at which participants shifted from approaching a monetary reward to avoiding a threat^48^. In our model, increasing the weight of dmPFC-to-vmPFC input favored information seeking, whereas increasing the weight of input in the reverse direction favored skipping. Future work applying deep learning models to fMRI data could generate testable systems-level hypotheses about how the direction of interactions between brain regions shapes behavior.

We propose that satisfying our curiosity, even when it offers no instrumental benefit, reflects an insatiable intrinsic drive for knowledge. This drive may stem from the inherent pleasure associated with the pursuit and acquisition of information. Paradoxically, however, the desire to expand our knowledge and reduce uncertainty can lead us to accept harm, potentially placing our own survival at risk. In the modern world, this intrinsic drive may also be exploited by online platforms through techniques such as clickbait, which can expose individuals to additional aversive experiences, including doomscrolling, and potentially serve as a gateway to the spread of harmful misinformation.

## Methods

### Participants

Across the six experiments, 1,334 participants were recruited: 37 in the in-person tarantula experiment (mean age = 32.78 years, SD = 12.61, range 19–64; 17 male, 20 female), 101 in the online rating experiment (mean age = 30.34 years, SD = 5.76, range 19–40; 50 male, 49 female, 2 preferred not to disclose sex), 614 in the online information-seeking task (mean age = 32.73 years, SD = 6.77, range 18–45; 273 male, 325 female, 16 preferred not to disclose sex), 207 in the information-selection task (mean age = 34.89 years, SD = 6.39, range 20–45; 109 male, 91 female, 7 preferred not to disclose sex), 30 right-handed participants with normal or corrected-to-normal vision in the fMRI experiment (mean age = 28.66 years, SD = 5.19, range 19–45; 17 male, 13 female), and 345 in the online validation experiment (mean age = 32.70 years, SD = 6.87, range 18–45; 182 female, 153 male, 10 preferred not to disclose sex). Participants were excluded from analysis if the task was not fully completed, including the questionnaires. Under a preregistered criterion, participants in the tarantula experiment were additionally excluded if they reported consistently low fear ratings (1–2) across the first six trials, indicating that the tarantula was not an effective aversive stimulus for them. These criteria led to the exclusion of 5 participants in the tarantula experiment, 1 participant in the online rating experiment, 128 participants in the online information-seeking experiment, 8 participants in the online information-selection experiment, and 65 in the online validation experiment.

Online experiments were conducted on Prolific. Eligible participants resided in the United States, were between 18 and 65 years of age, were fluent in spoken and written English, reported no history of psychiatric or neurological disorders, and had a Prolific approval rate of 95–100%. Participants were permitted to take part only once. All participants provided written informed consent. The study protocols were approved by the Institutional Review Board of the California Institute of Technology (approval numbers: IR25-1604 for the in-person tarantula experiment; IR25-1522 for the online rating experiment; IR25-1559 for the information-seeking and information-selection task, IR26-1715 for the validation task; and IR25-1593 for the fMRI experiment).

### Curiosity stimuli and measurements

We used GPT-4 to generate trivia facts with two sequential prompts. The first requested 22 topic categories: “Generate 22 of the most interesting trivia categories, or in other words, topic directions that are most likely to lead to intriguing trivia facts for adults. The topic should align with Western cultural interests and captivate audiences in Europe or North America”. The second prompt requested “Generate 30 little-known but highly intriguing trivia facts based on the trivia category specified. Each fact should be concise and accurate, approximately 80 words in length. Focus on trivia that aligns with Western cultural interests. Aim for a strong ‘wow’ factor”. “Avoid content related to politics, violence, explicit content, or drugs” was additionally included in both prompts.

The experimenters manually curated the generated material. A total of 230 trivia items were retained (Fig. S1). Each trivia item comprised a short clickbait statement, a trivia fact, and a corresponding image.

In each experiment, participants completed a clickbait rating session before the information-seeking session. During rating, they viewed each clickbait statement (e.g., ‘ocean sound’) and answered, ‘How interesting do you find this phrase?’ on a six-point scale from ‘Not interesting’ to ‘Very interesting’. These item-specific ratings indexed subjective curiosity.

### Information seeking under tarantula threat

The tarantula experiment used an apparatus comprising four enclosed boxes. Each box contained eight ping-pong balls placed in two rows, with all balls within each row positioned at the same distance from the entrance. Three boxes were labeled with an 18%, 36%, or 54% probability of containing a live, five-year-old Mexican red-knee tarantula; the fourth, safe box was labeled 0%. The assignment of threat levels to boxes was predetermined and counterbalanced across participants and remained fixed throughout the task.

The tarantula information-seeking task comprised 18 trials, with each combination of three curiosity levels and three threat levels presented twice. On each trial, a laptop positioned above the apparatus displayed a clickbait statement, and participants rated how much they wanted to know the answer in the absence of threat. Two options were then presented: the clickbait statement above one of the threat boxes and a skip option above the safe box. Participants selected one option and rated how scared they felt before reaching into a box. Then, they retrieved a ball from the clickbait box and showed it to the camera to reveal the corresponding trivia fact. At the end of the trial, participants rated how interesting they found the trivia fact. Retrieving a ball from the safe box forfeited the opportunity to view the trivia fact and was followed by a blank screen presented for the same duration as the trivia screen. Participants then rated how much regret they felt. All ratings were collected using a six-point scale.

The tarantula was relocated among the threat boxes three times during the experiment while participants waited outside the room. Participants wore protective gloves and safety glasses. Recordings from the internal cameras were used to measure how long each participant’s hand remained inside the selected box (Fig. 2L).

### Online information-seeking tasks

Three online experiments examined the effect of curiosity on information seeking under monetary risk. Participants were asked to rate 48 clickbait statements in the information-seeking and validation experiments and 128 statements in the information-selection experiment using a six-point scale. Population-level interest ratings (others’ interest) were obtained from an additional online experiment. Others’ interest was classified into four levels and served as external interest cues during choice.

All experiments used a 2D circular space divided into four color-coded sectors indicating probabilities of monetary loss of 20%, 40%, 60%, or 80%. Two options were pseudo-randomly placed within the sectors: a clickbait statement and a skip option in the information-seeking task and validation task, or two clickbait statements in the information-selection task without a skip option. The color of each clickbait statement indicated the average interest rating from others. Choosing the clickbait revealed the corresponding trivia fact and image for approximately 8 s, followed by an interest rating. Choosing skip resulted in a blank screen for the same duration, followed by a regret rating. Participants indicated their choice by moving a cursor from the center of space. Interest and regret were rated on six-point scales. Monetary feedback was provided at the end of each trial.

In the information-seeking and validation task, the skip option carried a risk one level lower than that of the clickbait, except at the lowest risk level. The task crossed four others’ interest levels with four risk levels, with three repetitions per combination, yielding 48 trials. The information-selection task crossed four others’ interest levels for option 1 with four others’ interest levels for option 2 and four risk levels, yielding 64 trials.

The online validation experiment used the same clickbait selection procedure as the information-seeking task and additionally assessed participants’ trial-level anxiety, perceived influence of others’ interest, perceived usefulness of trivia facts, and strength of intrinsic drive. Specifically, participants answered ‘Does your choice increase your anxiety?’ on a six-point scale after each choice. If the trivia option was chosen, participants viewed the trivia fact and answered, ‘Which of the following best describes the reason for your choice?’ by selecting either ‘Not useful but interesting to me’ or ‘Not interesting but useful to me’. They then rated how strongly the selected reason influenced their choice on a three-point scale (“Very little,” “Moderately,” or “Very much”).

At the end of the validation experiment, participants answered, ‘Overall, how much did you want to know the answers simply to satisfy your curiosity?’ on a six-point scale from ‘Not at all’ to ‘Very much’. They also answered, “Overall, were your choices based more on your own interest or on other people’s interest ratings shown by the colors?” Participants first selected either their own interest or others’ interest, then rated the influence of the selected source as “Very little”, “Moderately” or “Very much”.

In the online validation experiment, we fitted a mixed-effects logistic model to trivia choice (Fig. 3K). Self-rated interest, threat and post-choice anxiety varied across trials. For each participant, we averaged regret ratings across skip trials and ratings of interest versus usefulness across trivia trials. These averages and the reported influence of others’ interest relative to participants’ own interest were participant-level predictors. All predictors were standardized. The model included random intercepts for participants and items and uncorrelated participant-specific random slopes for self-rated interest and threat.

### fMRI task and electrical shock

The fMRI experiment used the same clickbait selection procedure as the information-seeking task. Participants chose whether to view a trivia fact or skip it based on others’ interest, their own interest, and the probability of receiving an electrical shock.

Before scanning, participants underwent an electrical shock calibration. Electrodes were placed on the underside of the wrist, approximately 1–2 inches below the palm. Shock intensity began at a low level and gradually increased until participants described it as “uncomfortable but not painful,” using a discomfort scale ranging from 0 (“not painful at all”) to 10 (“painful”). Shocks were delivered using an STMISOC stimulator with two LEAD110A leads (BIOPAC, Inc.) and two Telectrode T716 Ag/AgCl electrodes. Each shock consisted of two pulses separated by 0.03 s and was delivered during the outcome screen.

During scanning, participants sequentially completed a curiosity localizer session, a threat localizer session, and the information-seeking session. Responses were recorded using a two-button, MRI-compatible fiber-optic mouse (Nata Technologies). Participants rated 128 clickbait statements on a six-point scale in the curiosity localizer session. Each statement was preceded by a jittered fixation interval of 1–3 s. In the threat localizer session, a color cue indicated a 6%, 12%, 18%, or 24% probability of receiving an electrical shock. The cue was presented for 2–4 s, followed by a blank interval of 0.5–1.5 s. Participants then rated their anxiety on a six-point scale. Electrical shocks were delivered with cued probability at the end of each trial. The localizer comprised 80 trials, with 20 repetitions of each threat level. In the information-seeking session, the shock outcome preceded the trivia fact. On skip trials, the task advanced directly to the next trial after the shock outcome.

### Post-experimental questionnaires

Trait curiosity was assessed using the 25-item Five-Dimensional Curiosity Scale (5DC)^49^, which comprises five dimensions: joyous exploration, deprivation sensitivity, social curiosity, stress tolerance, and thrill seeking. Cognitive and somatic anxiety were assessed using the 21-item State-Trait Inventory for Cognitive and Somatic Anxiety (STICSA)^50^. Anxiety symptoms over the preceding week were assessed using the 21-item Depression Anxiety Stress Scales (DASS-21)^51^. Intolerance of uncertainty was assessed using the 27-item Intolerance of Uncertainty Scale (IUS)^52^. In the online validation experiment, participants completed the 5DC, STICSA, and an additional 13-item questionnaire assessing anticipated pleasure from natural and supernormal rewards^53^. This questionnaire comprises the eight-item Natural Pleasure Scale (NPS) and the five-item Supernormal Pleasure Scale (SNPS).

For the 5DC composite, we averaged standardized scores for joyous exploration, deprivation sensitivity, social curiosity and thrill seeking. We examined each of the five dimensions separately in the mediation analysis. We estimated indirect effects on the proportion of trivia choices through mean self-rated interest separately for low (levels 1–2) and high (levels 3–4) threat. We resampled participants 20,000 times with replacement.

### MRI acquisition and preprocessing

MRI data were acquired on a 3 T Siemens Prisma scanner with a 32-channel head coil at the Caltech Brain Imaging Center. Functional images were acquired with multiband echo-planar imaging (acceleration factor: 3; repetition time: 1,000 ms; echo time: 30 ms; flip angle: 60°; matrix: 64 × 64 × 42; voxel size: 3 × 3 × 3 mm^3^; 42 contiguous transverse slices). T1-weighted structural images were acquired with MPRAGE (repetition time: 2,550 ms; echo time: 1.63 ms; flip angle: 8°; matrix: 208 × 256 × 256; voxel size: 0.9 × 0.9 × 0.9 mm^3^). Stimuli were projected onto a screen at the rear of the scanner bore and viewed through a head-coil mirror. Foam padding was used to restrict head motion.

Functional data were preprocessed separately for each session using FSL FEAT (version 6.0.7)^54,55^. Preprocessing included motion correction, slice-timing correction, and high-pass temporal filtering with a 100-s cutoff. Susceptibility distortion was corrected using a field estimated with TOPUP from spin-echo images acquired with opposite phase-encoding directions^56^. Functional images were registered to the participant’s T1-weighted image using boundary-based registration, then to the MNI152 template using a 12-parameter affine transformation and resampled to volumes with 2-mm isotropic voxels. The data used to estimate multivoxel patterns were not spatially smoothed.

### Anatomical mask

We selected 18 bilateral ROIs from Automated Anatomical Labeling 3 atlas (AAL3)^57^. We selected the ventromedial prefrontal cortex (vmPFC, gyrus rectus) for its role in information valuation^21^ and the caudate (CAU) for its association with curiosity^6^. The nucleus accumbens (NAc) and olfactory cortex (OLF), which includes the olfactory tubercle, provided ventral striatal coverage^57^. We included the substantia nigra pars compacta (SNc) and ventral tegmental area (VTA) as dopaminergic midbrain regions implicated in curiosity^20^. We included the hippocampus (HPC) for its role in curiosity-related memory and escape decisions under threat^20,24^.

Threat and defense ROIs included the amygdala (AMY), insula (INS), and dorsal anterior cingulate cortex (dACC, ACC_sup) for threat processing^23,36^, the dorsomedial prefrontal cortex (dmPFC, Frontal_Sup_Medial) for defensive responses^22^, and the putamen (PUT) for responses to sustained threat^58^. The anterior, medial, and posterior orbitofrontal cortex (OFCant, OFCmed, and OFCpost) and medial orbital superior frontal gyrus (Frontal_Med_Orb) were included to examine choice valuation, regret, and approach–avoidance decisions^25,28,31^. The pregenual and subgenual ACC (ACC_pre and ACC_sub) and vmPFC were included to examine emotion regulation^59,60^.

The 18 ROIs defined the small volume for RSA correction. Across-participant representational connectivity used 16 bilateral ROIs. OFCmed and OFCpost were merged into the medial–posterior OFC (pmOFC), and ACC_pre and ACC_sub into the ventral ACC (vACC). The Transformer was trained on 19,880 voxels across the 18 ROIs after excluding white matter.

### Representational similarity analysis

First-level GLMs were fitted using FEAT in FSL to estimate trial-level activity in the curiosity and threat localizer, and information-seeking session (version 6.0.7). Each trial was modeled as a separate regressor with its onset and duration, convolved with a double-gamma hemodynamic response function. Temporal autocorrelation was modeled by FILM prewhitening. This GLM produced one beta image per trial, providing the multivoxel activity patterns used for subsequent searchlight-based RSA. Beta images were transformed to MNI space at 2-mm isotropic resolution. No spatial smoothing was applied before pattern similarity was calculated.

For each participant and session, searchlight RSA computed Pearson correlations between trial-level multivoxel patterns within a 6-mm-radius sphere. Similarities for unique off-diagonal trial pairs were regressed on the relevant predictors, and the beta coefficient of each predictor was assigned to the searchlight center. Participant coefficient maps were smoothed with a 5-mm FWHM Gaussian kernel before group inference.

### Curiosity and threat localizer effects

The localizer analyses tested whether trials associated with similar subjective curiosity or threat levels elicited more similar multivoxel activity patterns. In the curiosity localizer, each trial regressor spanned clickbait onset to the participant’s rating response, with fixation modeled separately. In the threat localizer, each trial regressor spanned threat-cue onset to the participant’s anxiety-rating response, with fixation and electrical shock periods modeled separately. Trial-level beta images from each localizer were analyzed using the searchlight procedure described above. For both localizers, trials were classified within each participant into low (at or below the median) and high (above the median) categories based on self-reported ratings. Pattern similarities for all unique trial pairs were entered into a GLM with an indicator coded 1 when both trials belonged to the same rating category and 0 otherwise.

### Curiosity and threat effects in information seeking

Decision-period beta images were used to model curiosity and threat effects during information seeking, with fixation, delivered shock, trivia presentation and rating periods as nuisance regressors. Trial pairs were retained when both trials had the same self-rated interest (1–6) and threat level (1–4). At each searchlight, pattern similarity was regressed on self-rated interest, threat and their product, with indicators for trivia choices (chosen trivia on both trials: 1, otherwise 0) and others’ interest as controls. This model estimates how similarity among level-matched pairs varies with curiosity and threat levels.

Shock-period beta images were estimated in a separate first-level GLM, with other task periods modeled as nuisance regressors. Two separate RSA models estimated self-rated interest coefficients for trivia and skip trials, respectively, while including controls for trivia choice, threat levels, others’ interest and shocks delivered on both trials.

### Across-participant representational connectivity for curiosity and threat

Across-participant representational connectivity was estimated separately for decision and shock periods and for trivia and skip choices. Within each ROI, Pearson similarities were calculated between multivoxel activity patterns for trial pairs matched on self-rated interest and threat levels. For each participant and ROI, a GLM regressed z-standardized pattern similarity on self-rated interest, threat and their interaction, controlling whether the two trials had the same level of others’ interest. To identify connectivity networks associated with curiosity, threat, and their interaction, Pearson correlations were calculated across participants between ROI-specific GLM coefficients for all 120 unique pairs among the 16 ROIs.

### Transformer model architecture

We used a transformer^40^ for two purposes: to test whether BOLD activity across the ROIs predicted information-seeking choices, and to assess whether changing directed attention between ROIs altered the model’s choices. This extended the RSA analyses by linking interactions between ROI representations to predicted behavior.

The model received trial-level BOLD time courses from the anatomical ROIs. Learned spatial and temporal projections combined voxelwise BOLD signals within each ROI into a 64-dimensional token. A learned ROI-identity embedding and a spatial positional encoding derived from the ROI’s MNI centroid coordinates were added to each token. The tokens were then processed by a transformer encoder with one layer and four attention heads. The feed-forward layer contained 128 units, with dropout of 0.2. Four prediction heads combined encoded ROI scores with learned weights to estimate trivia-choice probability, self-rated interest, threat level, and others’ interest (Fig. S11). Mouse-trajectory prediction was included as an additional learning objective to help distinguish BOLD activity associated with curiosity, threat, and others’ interest from activity associated with cursor movement. A transformer decoder with one layer and four attention heads received the encoder-derived BOLD representation, choice, the angular positions of the trivia and skip options, and the orientation of the background sectors. A final linear layer mapped the decoder outputs to two-dimensional cursor coordinates at each of 50 time points.

### Model training and predictive evaluation

Each trial’s BOLD input spanned fixation onset to the next fixation onset and was resampled to 18 time points. BOLD signals were standardized separately for each voxel within each participant across trials and time points. Self-rated interest, threat, and others’ interest were min–max scaled to 0–1 within each participant to match the range of the sigmoid outputs. Mouse trajectories were resampled to 50 two-dimensional positions.

Performance was evaluated using 30-fold leave-one-participant-out cross-validation. In each fold, one participant was held out for testing. Trials from the remaining 29 participants were randomly split into training (85%) and validation (15%) sets, which remained fixed throughout that fold.

The training objective combined class-balanced binary cross-entropy for choice, smooth-L1 loss for trajectories, and mean-squared error for the three rating targets. An L1 penalty of 0.001 was applied to the ROI readout weights. Parameters were optimized using AdamW with an initial learning rate of 0.0003, weight decay of 0.02, and a batch size of 16. Models were trained for up to 80 epochs, with validation loss evaluated after each epoch. Training stopped early after 15 consecutive epochs without an improvement of at least 0.0001.

### Transformer activity analysis and attention modulation

We conducted two complementary analyses of the trained transformer. First, we examined regional BOLD-derived signals associated with curiosity, threat, and their interaction for comparison with the RSA findings. Second, we manipulated directed attention between ROIs to determine which connections increased or decreased the model’s tendency to choose the trivia.

### Regional curiosity, threat, and interaction signals

To examine regional curiosity and threat signals, we extracted ROI-specific scores from the corresponding prediction heads. After the BOLD signals were processed by the encoder, each prediction head generated a scalar score for each ROI and multiplied it by a learned ROI-specific weight. These weighted scores were summed across ROIs, combined with a bias, and passed through a sigmoid to generate the prediction. Regional curiosity and threat signals were defined as the weighted scores from their respective prediction heads. A model-derived curiosity × threat interaction signal was calculated by multiplying the unweighted curiosity and threat scores within each trial and ROI. For each participant and ROI, we averaged the curiosity and threat prediction scores and their interaction separately across trivia and skip trials. Two-sided one-sample *t*-tests assessed whether these participant-level means differed from zero.

### Directed attention modulation

To assess how directed attention between ROIs influenced predicted choices, we varied attention along one source-to-receiver connection at a time while keeping all trained model parameters fixed. Each connection was evaluated at six equally spaced attention levels, from zero to an upper bound. This bound was determined from attention scores extracted across all participants and defined as the largest observed value remaining after excluding values more than three standard deviations above the mean. The same adjustment was applied across all attention heads, and the model recomputed *P*(trivia) at each level. Predictions from the unmodified model served as the baseline.

For each participant and directed connection, GLMs were used to relate the recomputed trivia-choice probabilities to self-rated interest, threat, their interaction, and the manipulated attention level (gain). Self-rated interest and threat were standardized within participants before calculating their interaction. Each GLM included an intercept and all 128 trials at each of the six attention levels. The gain coefficient quantified the change in trivia-choice log odds per unit increase in gain, controlling for self-rated interest, threat, and their interaction. Positive coefficients indicated that increasing attention along the connection promoted trivia choices, whereas negative coefficients indicated that it suppressed trivia choices.

For group-level analysis, the 18 model ROIs were grouped into 15 analysis ROIs. The medial orbital part of the superior frontal gyrus and anterior orbitofrontal cortex were combined as amOFC; the medial and posterior orbitofrontal cortices as pmOFC; and the pregenual and subgenual anterior cingulate cortices as vACC. The remaining ROIs were retained individually. Gain coefficients for connections belonging to the same directed pair of analysis ROIs were averaged within participant and tested against zero using two-sided one-sample *t*-tests.

### Statistical inference

Unless otherwise specified, coefficient and condition comparisons were assessed using two-sided *t*-tests or repeated-measures ANOVA. Associations between individual-difference measures were assessed using Pearson correlations. Choice accuracy was tested using participant-level differences from permutation chance, AUC against 0.5, and prediction correlations against zero. Effect sizes were reported as Cohen’s *d*, Pearson’s *r*, or partial *η*^2^, as appropriate. Searchlight RSA for the localizers and the decision and shock periods was assessed using one-sample permutation tests in FSL randomise, with 5,000 permutations, an initial voxelwise threshold of uncorrected *P* < 0.01, and cluster-based correction at *P* < 0.05 within the anatomical small volume. If no significant clusters were identified, a more liberal threshold of *P* < 0.05 was used. For transformer-derived regional signals, 10,000 participant-level sign-flip permutations were performed. In each permutation, the same random sign was applied to each participant across all 18 ROIs, the three effects (curiosity, threat, and their interaction), and both choice conditions (trivia and skip). The 95th percentile of the absolute *t* statistics across these 108 comparisons was calculated for each permutation. The 95th percentile of the resulting permutation distribution served as the threshold for identifying positive effects. Bonferroni correction was applied separately to behavioral correlations, indirect effects in the mediation analyses, representational connectivity and directed attention modulation.

## Data availability

Behavioral and fMRI data are available at Science Data Bank (https://doi.org/10.57760/sciencedb.0175h).

## Code availability

The task was developed in Unity (6000.0.62f1). Behavioral and representational similarity analyses used custom Python scripts; MRI preprocessing used FSL (6.0.7) and FreeSurfer (7.3.2); and transformer modeling and attention modulation analyses used PyTorch (2.13.0). GitHub hosts the task code (https://github.com/Curiosity-Fear-Decision-Making/Curiosity-Fear-Decision-Making-Task), Python analysis scripts (https://github.com/Curiosity-Fear-Decision-Making/Customized_python_code_for_curiosity_project), and transformer analyses (https://github.com/Curiosity-Fear-Decision-Making/Transformer-model-based-analysis-for-the-curiosity-study).

## Acknowledgments

We thank Wenning Deng for assistance with fMRI scanning, Noah S. Okada for assistance with the fMRI pilot experiment, and J. Michael Tyszka for assistance with MRI sequence and parameter optimization.

## Author contributions

Conceptualization: BZ, DM

Methodology: BZ, DM

Investigation: BZ, ET, CHN

Formal analysis and computational modeling: BZ

Supervision: DM

Writing – original draft: BZ, DM

Writing – review & editing: BZ, ET, CHN, DM

All authors discussed the results and approved the final manuscript.

## Supplementary Information

**Fig. S1.**
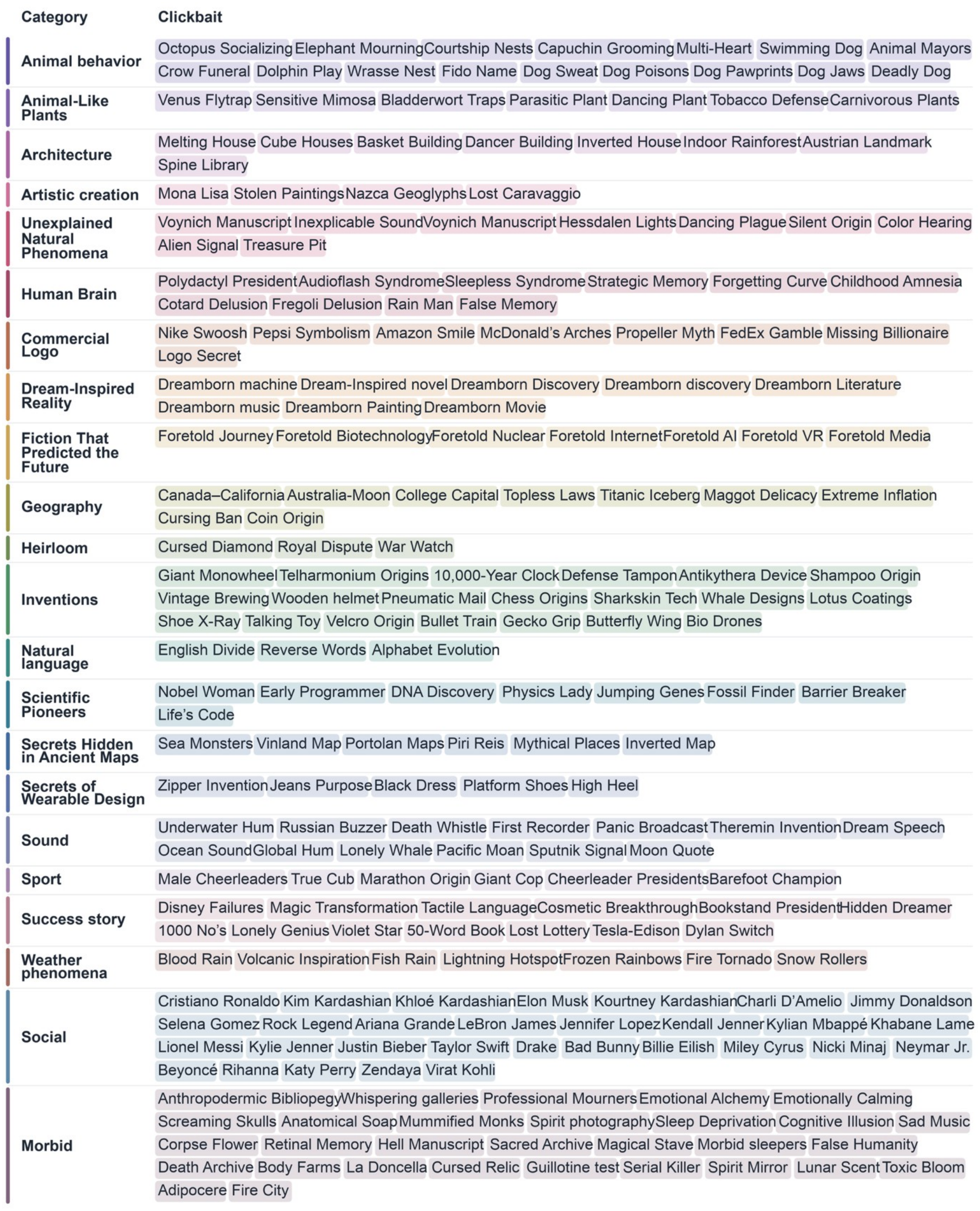
Trivia categories and curated clickbait. Background colors indicate categories. All 230 clickbait statements are shown.

**Fig. S2.**
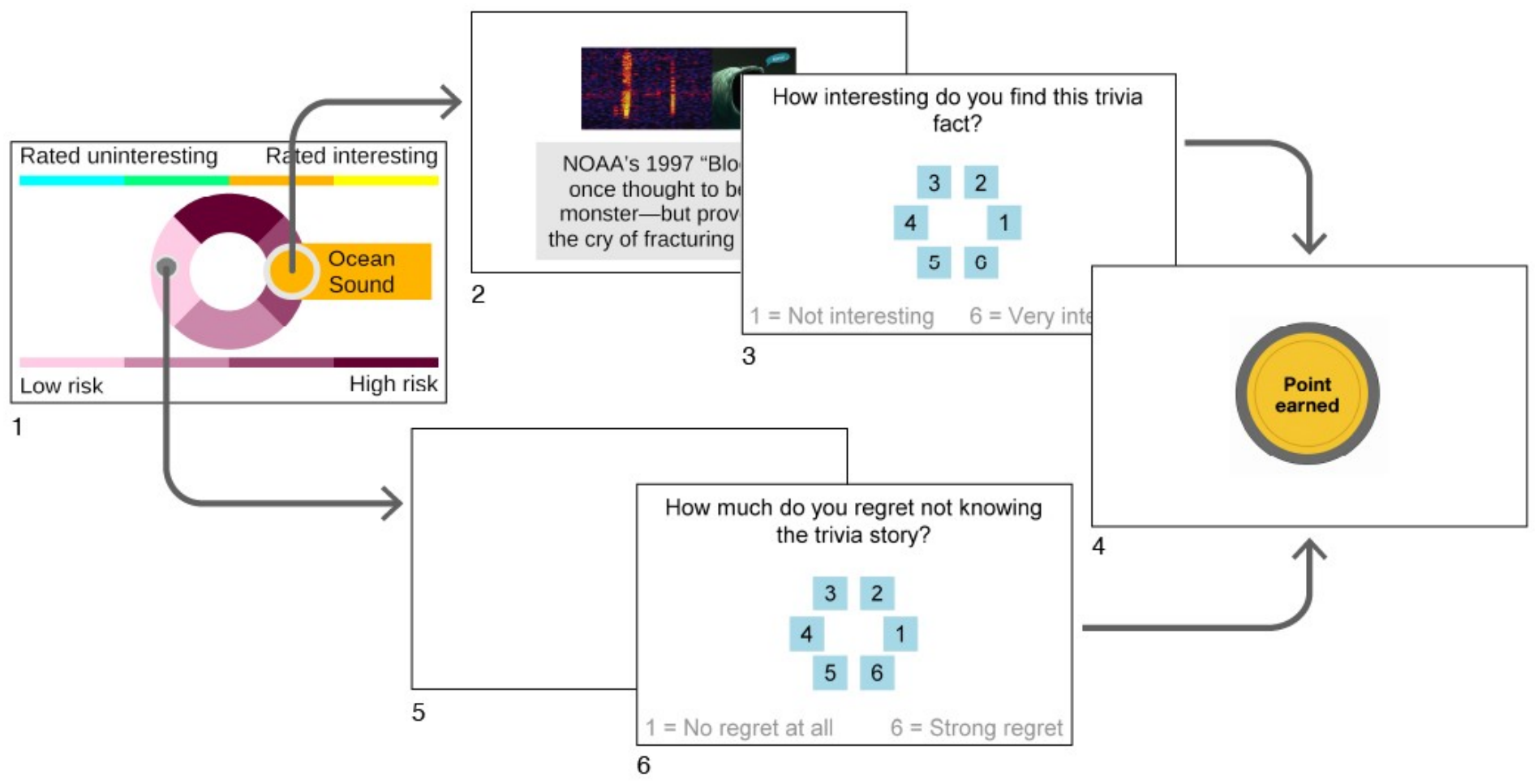
The online information-seeking task. (1) Participants chose between a clickbait cue and a gray skip option. The clickbait color indicated others’ interest, and the background sectors indicated monetary risk. Choosing the trivia revealed a trivia fact and image (2), followed by a six-point interest rating (3). Skipping produced a blank screen of equal duration (5), followed by a six-point regret rating (6). Both choices ended with monetary feedback (4).

**Fig. S3.**
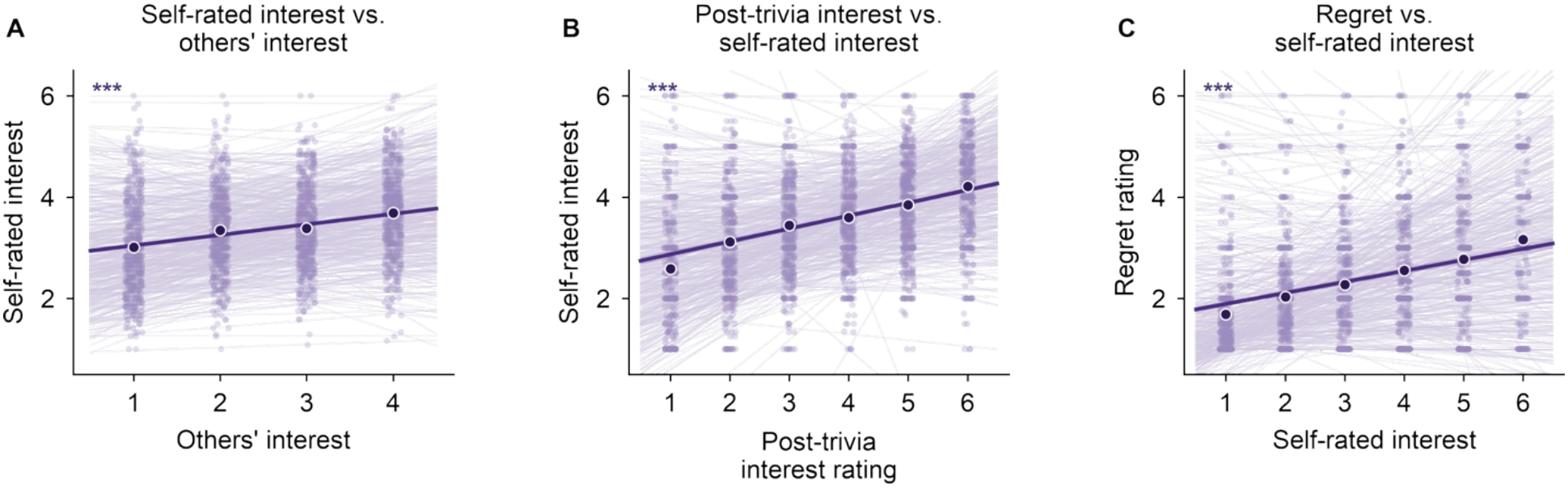
Behavioral validation in the online information-seeking experiment. (A & B) Self-rated interest was positively associated with others’ interest and post-trivia interest. (C) Regret after skipping increased with self-rated interest. Participant coefficients were tested with two-sided one-sample *t*-tests. Points represent participants; summary lines and shading indicate means ± SEM. \**P* < 0.05, \*\**P* < 0.01, \*\*\**P* < 0.001.

**Fig. S4.**
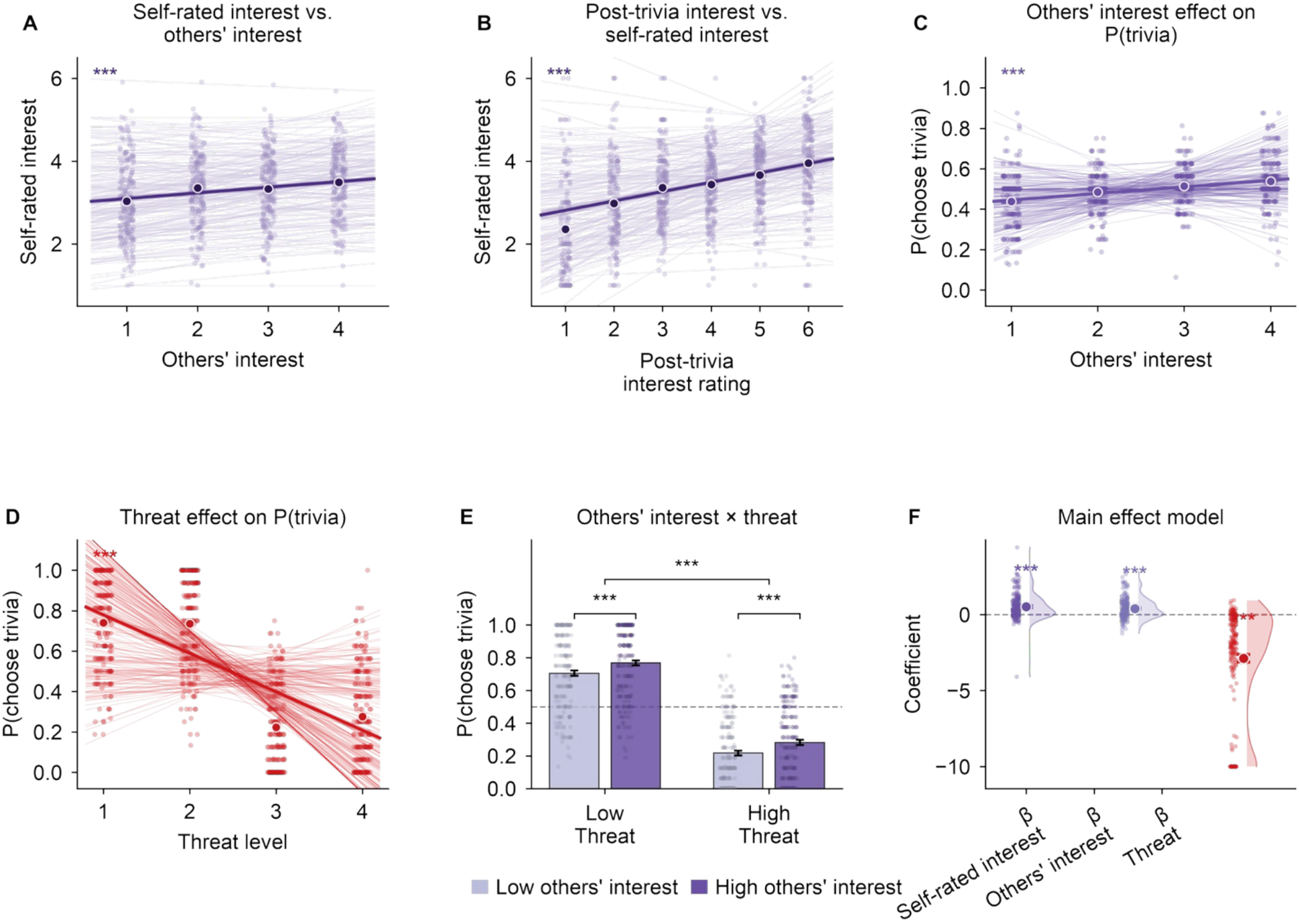
Behavioral validation in the online information-selection experiment. (A & B) Self-rated interest was positively associated with others’ interest and post-trivia interest. (C & D) Selection increased with others’ interest level and decreased with threat. (E) Repeated measures ANOVA identified others’ interest and threat effects, without significant interaction. Others’ interest effect was significant at both threat levels. (F) In a logistic model, self-rated interest and others’ interest had positive coefficients, and threat had a negative coefficient. Tests were two-sided. Points indicate participants; error bars and shading indicate SEM. \**P* < 0.05, \*\**P* < 0.01, \*\*\**P* < 0.001; n.s., not significant.

**Fig. S5.**
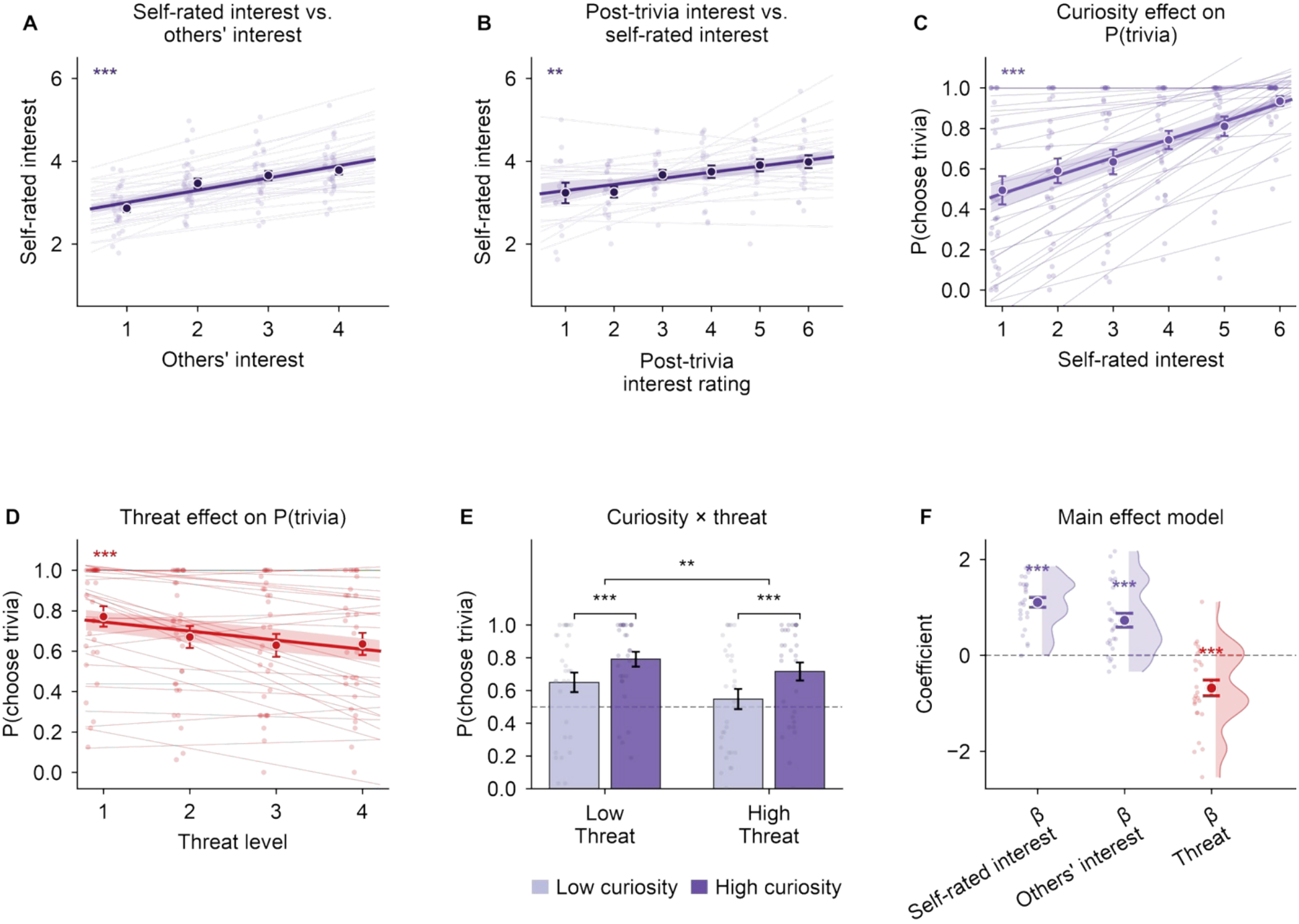
Behavioral validation in the fMRI experiment. (A & B) Self-rated interest was positively associated with others’ interest and post-trivia interest. (C & D) Trivia choice increased with self-rated interest and decreased with threat. (E) Repeated-measures ANOVA identified self-rated interest and threat effects, without significant interaction. Self-rated interest was significant under both threat levels. (F) Logistic regression identified positive self-rated interest and others’ interest coefficients and a negative threat coefficient. Tests were two-sided. Points indicate participants; error bars and shading indicate SEM. \**P* < 0.05, \*\**P* < 0.01, \*\*\**P* < 0.001; n.s., not significant.

**Fig. S6.**
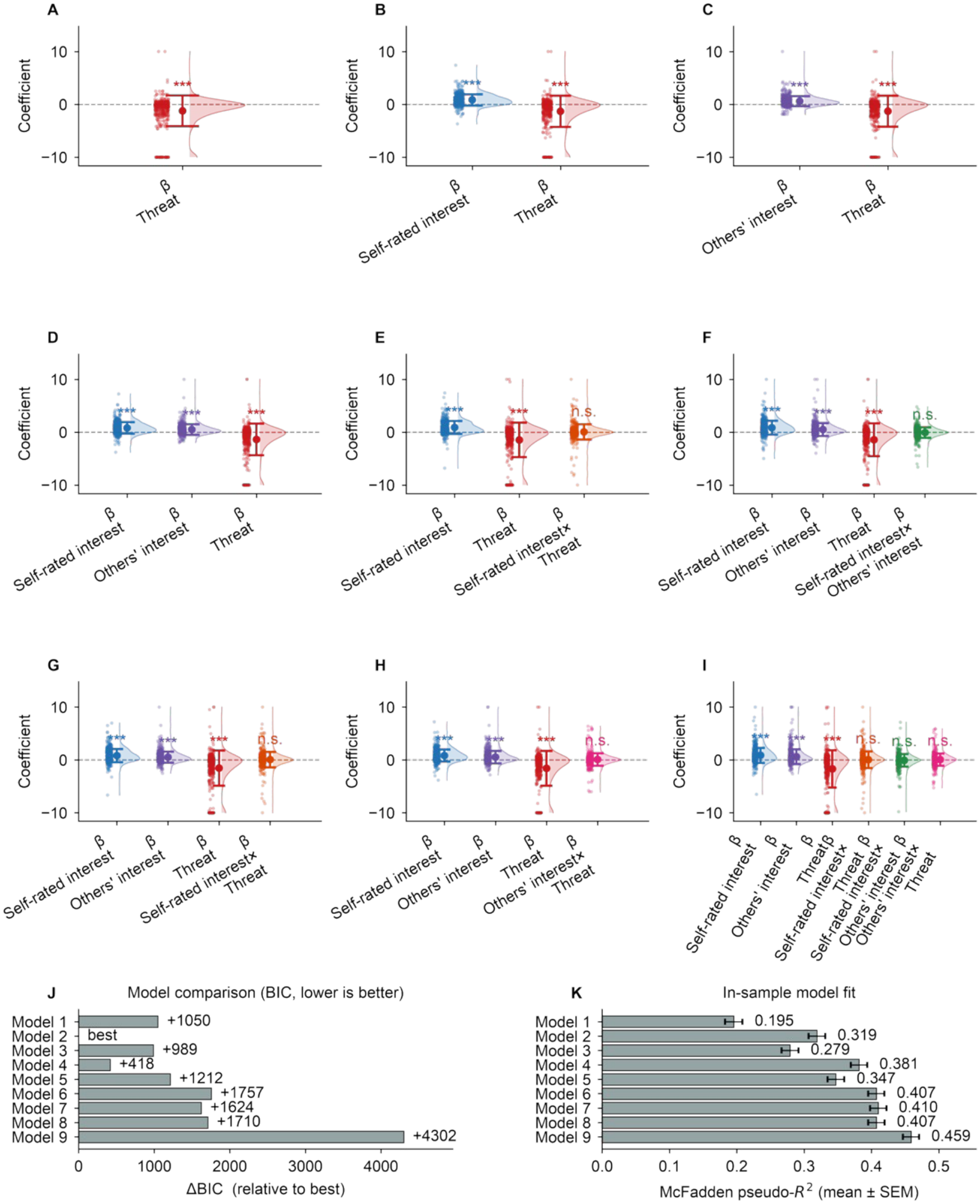
The self-rated interest and threat model is preferred among candidate choice models by BIC. (A–I) Logistic coefficients for nine models: threat alone (A); self-rated interest and threat (B); others’ interest and threat (C); all three main effects (D); self-rated interest, threat, and their interaction (E); all three main effects plus self-rated interest × others’ interest (F), self-rated interest × threat (G), or others’ interest × threat (H); and all three main effects plus all pairwise interactions (I). (B) Self-rated interest and threat had opposing effects. (D) Self-rated interest and others’ interest remained positive and threat negative. (I) No significant pairwise interaction was found. (J) Summed ΔBIC relative to Model 2 (B), which had the lowest BIC; adding others’ interest increased BIC. (K) McFadden pseudo-R² summarizes in-sample fit. Points and densities show participant coefficients; summaries indicate mean ± SD (A–I) or mean ± SEM (K). \**P* < 0.05, \*\**P* < 0.01, \*\*\**P* < 0.001; n.s., not significant.

**Fig. S7.**
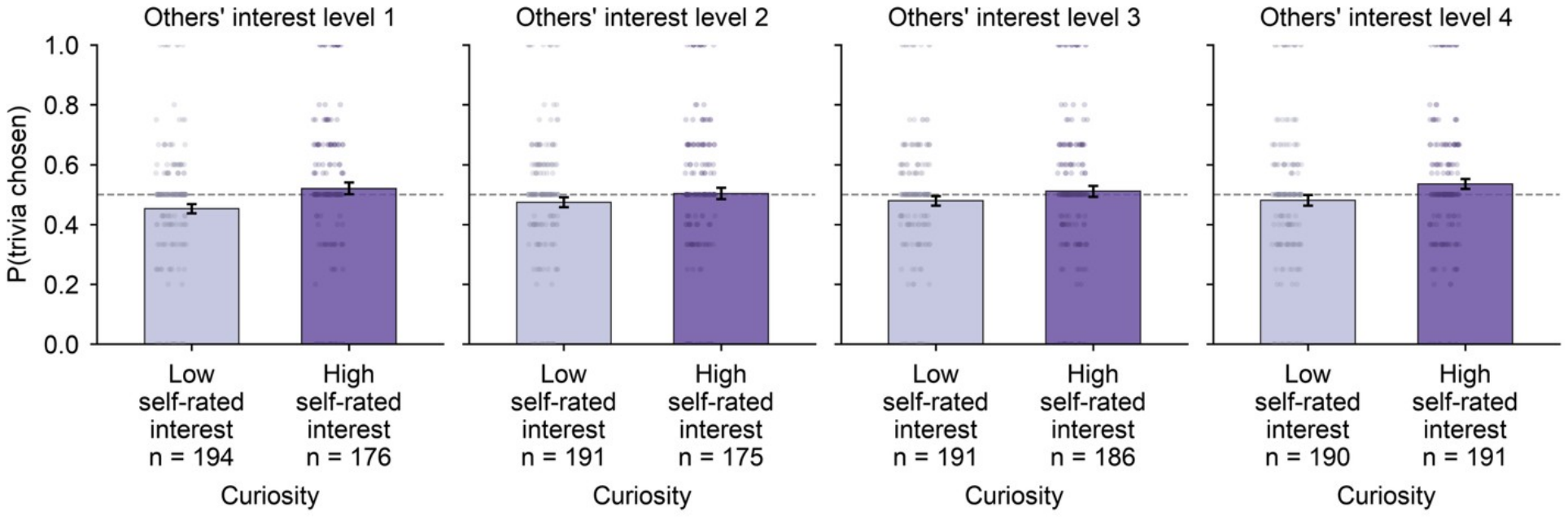
Trivia choice by self-rated curiosity at matched others’ interest. Trials with identical others’ interest levels for the two options were grouped by others’ interest levels (1–4, left to right). Self-rated interest within each others’ interest group was classified as low (levels 1–3) or high (levels 4–6) self-rated interest. Choice proportions were calculated separately for each participant and condition, then averaged across participants. Bars show means ± SEM; dots represent individual participants. Numbers below bars indicate the number of participants. A 4 × 2 repeated measures ANOVA identified a main effect of self-rated interest, without a significant effect for others’ interest or interaction.

**Fig. S8.**
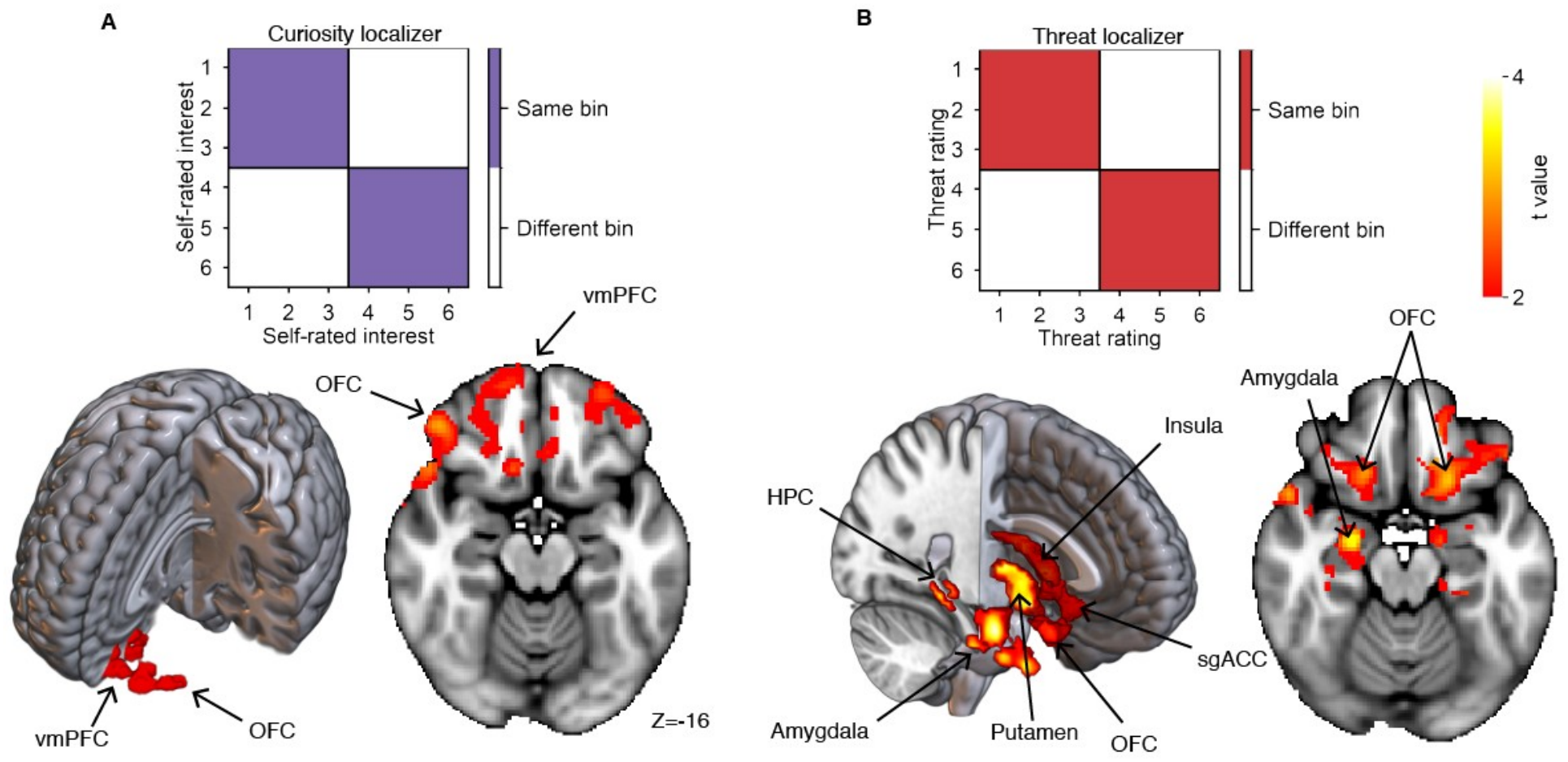
Curiosity and threat localizers identify rating-related pattern similarity. (A) Curiosity-related similarity in vmPFC and OFC. (B) Threat-related similarity in amygdala, insula, hippocampus (HPC), putamen, subgenual ACC (sgACC), and OFC. Each localizer used participant-specific low/high categories based on its subjective ratings (low: at or below the median; high: above the median). Colored cells denote within-category pairs and white cells between-category pairs. Searchlight RSA tested greater similarity within than between categories. Positive effects were evaluated with cluster-based permutation inference (uncorrected threshold *P* < 0.05, FWE-corrected *P* < 0.05 within the anatomical small-volume mask). Color bars indicate group *t* statistics; coordinates are in MNI space.

**Fig. S9.**
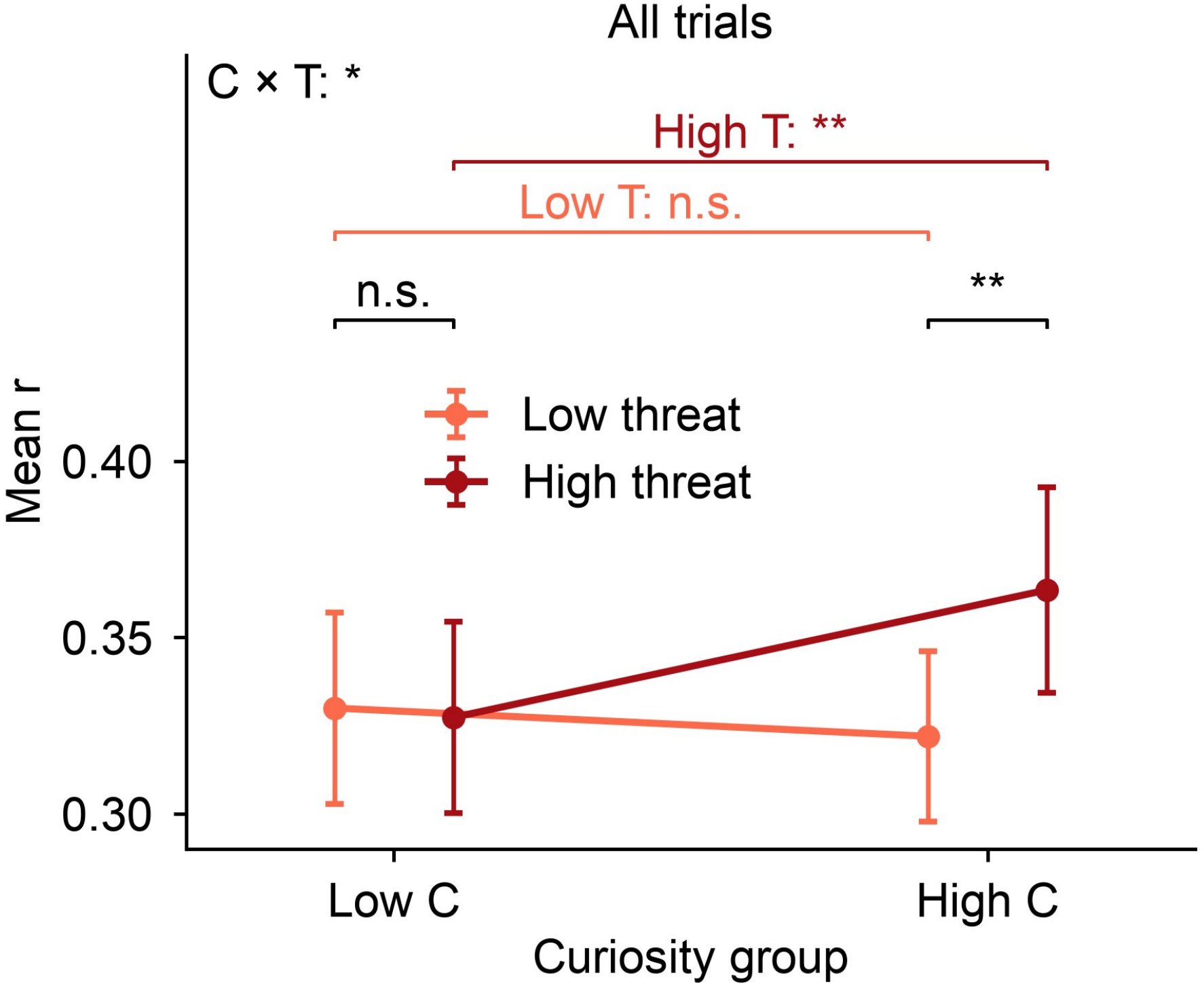
Curiosity × threat interaction in OFC pattern similarity. Pattern similarity was averaged across all voxels in the OFC-overlapping cluster selected from the curiosity × threat RSA map (339 voxels). Across all trials, repeated-measures ANOVA showed significant effects of curiosity (*P* = 0.039), threat (*P* = 0.013), and their interaction (*P* = 0.017). Similarity increased with curiosity under high threat and with threat under high curiosity; neither corresponding simple effect was significant at the low level of the other factor. Light and dark red denote low and high threat, respectively. Points indicate across-participant means; error bars indicate SEM. \**P* < 0.05, \*\**P* < 0.01; n.s., not significant.

**Fig. S10.**
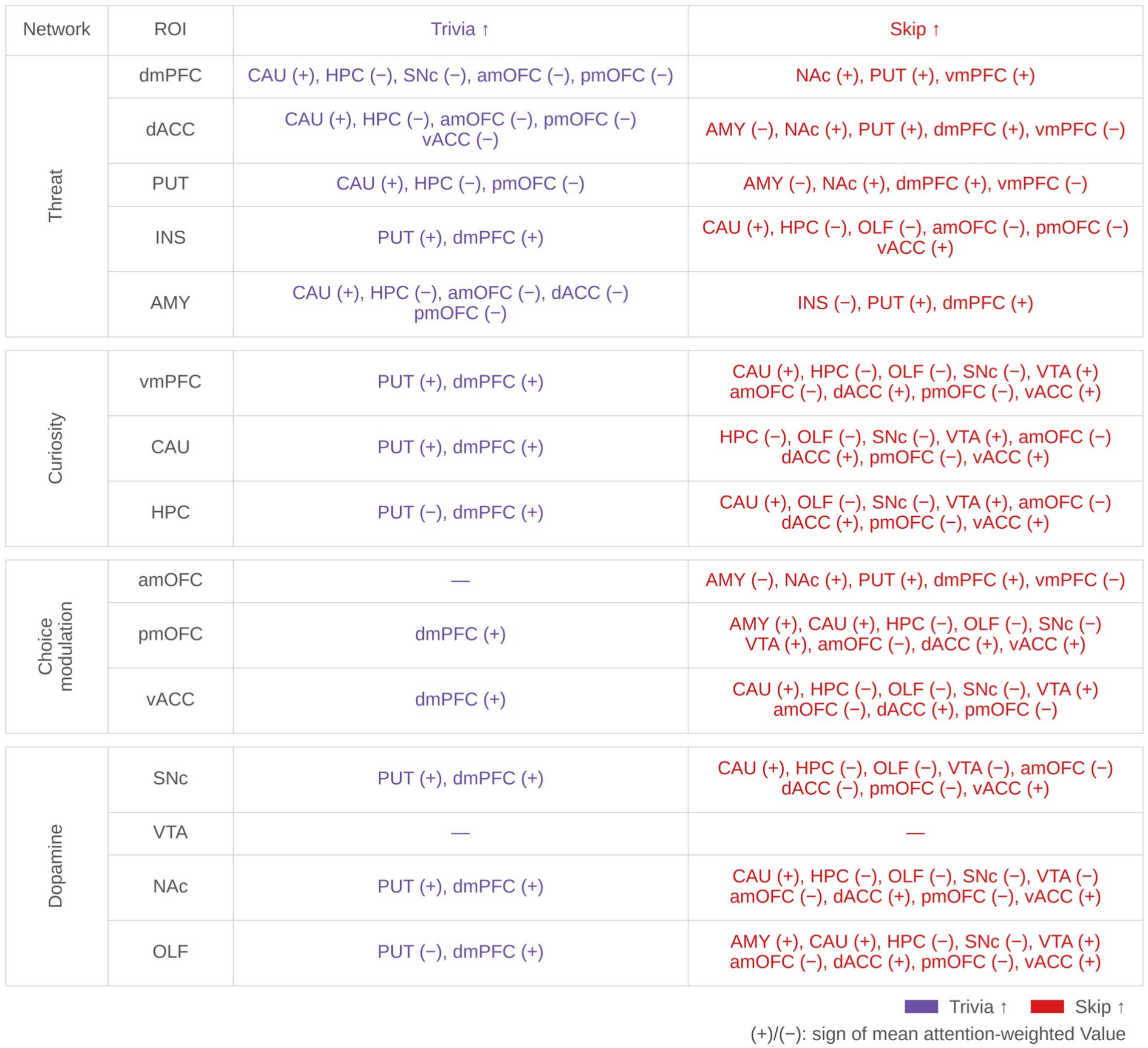
Significant directed attention connections associated with model choice. Each row identifies a receiving ROI. The ROIs listed in each cell provide input to that ROI. Parenthetical (+)/(−) signs indicate positive/negative mean attention-weighted Value components in the original model. Purple and red indicate connections whose strengthening increased trivia and skip probabilities, respectively. Connections survived Bonferroni correction as described in Methods. A dash indicates no significant connection in that category. ROI abbreviations are defined in Methods.

**Fig. S11.**
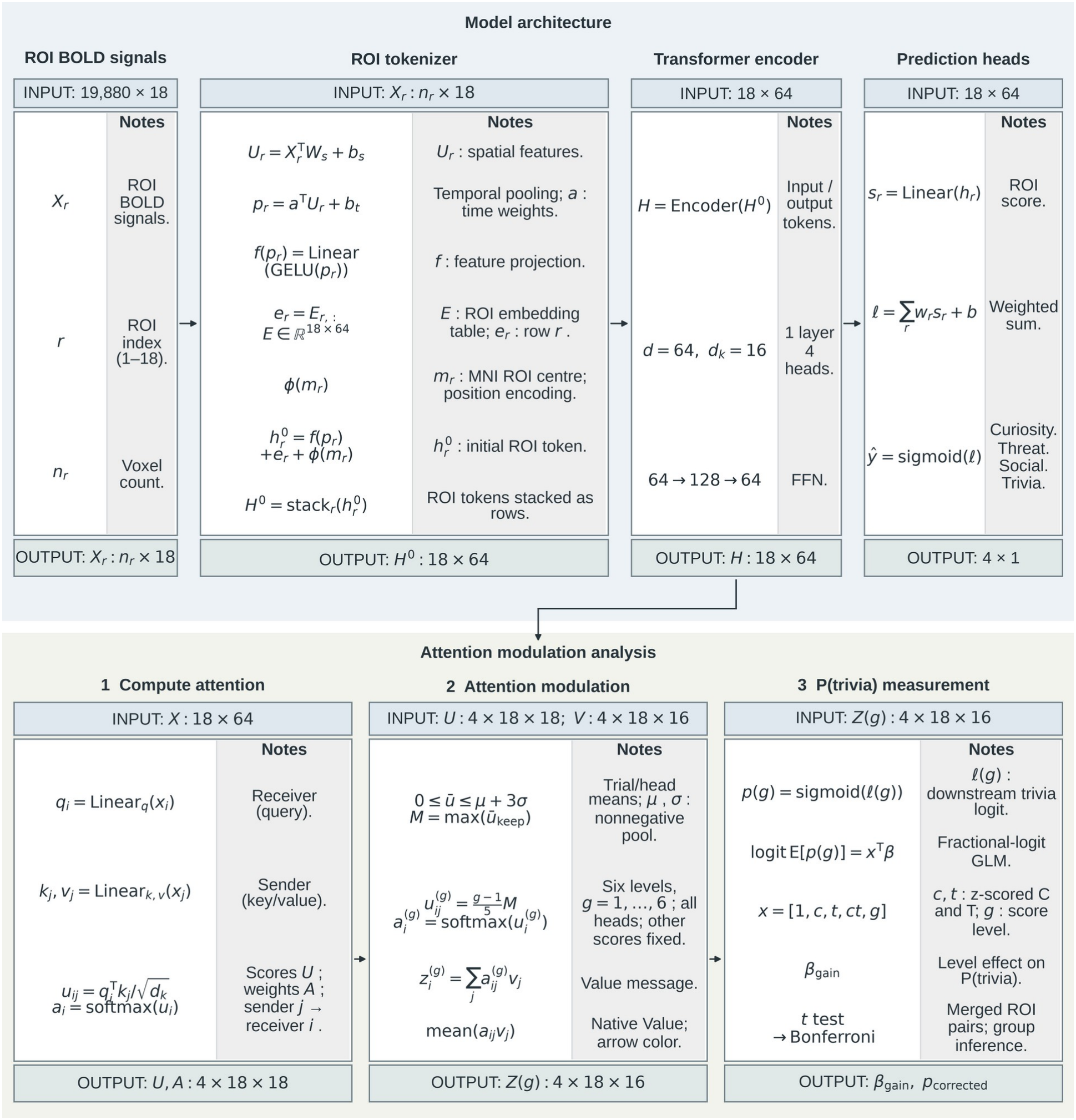
Transformer architecture and attention analysis. Top: BOLD signals from 19,880 voxels and 18 time points per trial were projected into 18 ROI tokens. A one-layer, four-head transformer predicted self-rated interest, threat, others’ interest and trivia choice. Bottom: we varied one attention score at a time and applied the softmax function before recomputing *P*(trivia). A GLM estimated the gain effect, controlling for self-rated interest, threat and their interaction.

## References

1. White, R. W. Motivation reconsidered: The concept of competence. Psychol. Rev. 66, 297–333 (1959).

2. Poli, F., O’Reilly, J. X., Mars, R. B. & Hunnius, S. Curiosity and the dynamics of optimal exploration. Trends Cogn. Sci. 28, 441–453 (2024).

3. Kobayashi, K., Ravaioli, S., Baranès, A., Woodford, M. & Gottlieb, J. Diverse motives for human curiosity. *Nat*. Hum. Behav. 3, 587–595 (2019).

4. Monosov, I. E. Curiosity: Primate neural circuits for novelty and information seeking. Nat. Rev. Neurosci. 25, 195–208 (2024).

5. Loewenstein, G. The psychology of curiosity: A review and reinterpretation. Psychol. Bull. 116, 75 –98 (1994).

6. Kang, M. J. et al. The wick in the candle of learning: Epistemic curiosity activates reward circuitry and enhances memory. Psychol. Sci. 20, 963–973 (2009).

7. FitzGibbon, L., Lau, J. K. L. & Murayama, K. The seductive lure of curiosity: Information as a motivationally salient reward. Curr. Opin. Behav. Sci. 35, 21–27 (2020).

8. Mobbs, D., Tashjian, S. M. & Silston, B. A mutualism, affiliation and status seeking (MASS) framework of fundamental affective dynamics and their survival benefits. In Affect Dynamics (eds Waugh, C. E. & Kuppens, P.) 181–210 (Springer, 2021).

9. Hardin, C. D. & Higgins, E. T. Shared reality: How social verification makes the subjective objective. In Handbook of Motivation and Cognition*, Vol.* 3*. The Interpersonal Context* (eds Sorrentino, R. M. & Higgins, E. T.) 28–84 (The Guilford Press, 1996).

10. Tinbergen, N. Social releasers and the experimental method required for their study. Wilson Bull. 60, 6–51 (1948).

11. Staddon, J. E. R. A note on the evolutionary significance of “supernormal” stimuli. Am. Nat. 109, 541–545 (1975).

12. Barrett, D. Supernormal Stimuli: How Primal Urges Overran Their Evolutionary Purpose (W. W. Norton & Company, 2010).

13. Barrett, D. Supernormal stimuli in the media. In The Cambridge Handbook of Evolutionary Perspectives on Human Behavior (eds Workman, L., Reader, W. & Barkow, J. H.) 527–537 (Cambridge University Press, 2020).

14. Outomuro, D., Urhan, A. U., Brodin, A. & Johansson, F. Preference for supernormal stimuli tends to override initially learned associations for conspicuous prey traits: implications from a laboratory study. J. Ethol. 38, 365–371 (2020).

15. Cantlon, J. F. & Piantadosi, S. T. Uniquely human intelligence arose from expanded information capacity. Nat. Rev. Psychol. 3, 275–293 (2024).

16. Qiu, J. & Golman, R. Curiosity in news consumption. Appl. Cogn. Psychol. 38, e4195 (2024).

17. Aubin Le Quéré, M. & Matias, J. N. When curiosity gaps backfire: Effects of headline concreteness on information selection decisions. Sci. Rep. 15, 994 (2025).

18. Gray, J. A. & McNaughton, N. The Neuropsychology of Anxiety: An Enquiry into the Function of the Septo-Hippocampal System 2nd edn (Oxford University Press, 2000).

19. Mobbs, D. et al. Survival in a world of complex dangers. Neurosci. Biobehav. Rev. 167, 105924 (2024).

20. Gruber, M. J., Gelman, B. D. & Ranganath, C. States of curiosity modulate hippocampus-dependent learning via the dopaminergic circuit. Neuron 84, 486–496 (2014).

21. Kobayashi, K. & Hsu, M. Common neural code for reward and information value. Proc. Natl. Acad. Sci. U.S.A. 116, 13061–13066 (2019).

22. Jercog, D. et al. Dynamical prefrontal population coding during defensive behaviours. Nature 595, 690–694 (2021).

23. Mobbs, D., et al. Neural activity associated with monitoring the oscillating threat value of a tarantula. Proc. Natl. Acad. Sci. U.S.A. 107, 20582–20586 (2010).

24. Qi, S., et al. How cognitive and reactive fear circuits optimize escape decisions in humans. Proc. Natl. Acad. Sci. U.S.A. 115, 3186–3191 (2018).

25. Blanchard, T. C., Hayden, B. Y. & Bromberg-Martin, E. S. Orbitofrontal cortex uses distinct codes for different choice attributes in decisions motivated by curiosity. Neuron 85, 602–614 (2015).

26. Bussell, J. J. et al. Representations of the intrinsic value of information in mouse orbitofrontal cortex. Nat. Neurosci. 29, 2261–2272 (2026).

27. Morrison, S. E. & Salzman, C. D. The convergence of information about rewarding and aversive stimuli in single neurons. J. Neurosci. 29, 11471–11483 (2009).

28. Starkweather, C. K. et al. Intracranial recordings in humans reveal differential contributions of medial and lateral orbitofrontal cortex to approach–avoidance decision-making. Nat. Neurosci. 29, 3071–3080 (2026).

29. Hornak, J. et al. Changes in emotion after circumscribed surgical lesions of the orbitofrontal and cingulate cortices. Brain 126, 1691–1712 (2003).

30. Camille, N. et al. The involvement of the orbitofrontal cortex in the experience of regret. Science 304, 1167–1170 (2004).

31. Coricelli, G. et al. Regret and its avoidance: A neuroimaging study of choice behavior. Nat. Neurosci. 8, 1255–1262 (2005).

32. Blom, J. N. & Hansen, K. R. Click bait: Forward-reference as lure in online news headlines. J. Pragmat. 76, 87–100 (2015).

33. Scott, K. You won’t believe what’s in this paper! Clickbait, relevance and the curiosity gap. J. Pragmat. 175, 53–66 (2021).

34. Jácobo-Morales, D. & Marino-Jiménez, M. Clickbait: Research, challenges and opportunities – A systematic literature review. Online J. Commun. Media Technol. 14, e202458 (2024).

35. Lau, J. K. L., Ozono, H., Kuratomi, K., Komiya, A. & Murayama, K. Shared striatal activity in decisions to satisfy curiosity and hunger at the risk of electric shocks. *Nat*. Hum. Behav. 4, 531–543 (2020).

36. Fullana, M. A. et al. Neural signatures of human fear conditioning: An updated and extended meta-analysis of fMRI studies. Mol. Psychiatry 21, 500–508 (2016).

37. Steiner, A. P. & Redish, A. D. Behavioral and neurophysiological correlates of regret in rat decision-making on a neuroeconomic task. Nat. Neurosci. 17, 995–1002 (2014).

38. Chua, H. F., Gonzalez, R., Taylor, S. F., Welsh, R. C. & Liberzon, I. Decision-related loss: Regret and disappointment. Neuroimage 47, 2031–2040 (2009).

39. Nicolle, A., Bach, D. R., Frith, C. & Dolan, R. J. Amygdala involvement in self-blame regret. Soc. Neurosci. 6, 178–189 (2011).

40. Vaswani, A. et al. Attention is all you need. Adv. Neural Inf. Process. Syst. 30, 5998–6008 (2017).

41. Shin, D. D. & Kim, S.-I. Homo curious: Curious or interested? Educ. Psychol. Rev. 31, 853–874 (2019).

42. Ajuwon, V., Monteiro, T., Schnell, A. K. & Clayton, N. S. To know or not to know? Curiosity and the value of prospective information in animals. Learn. Behav. 53, 114–127 (2025).

43. March, D. S. Morbid curiosity as an adapted motivation to explore ambiguous but survival-relevant stimuli. Psychol. Rev. 10.1037/rev0000613 (2026).

44. Charpentier, C. J. et al. Anxiety increases information-seeking in response to large changes. Sci. Rep. 12, 7385 (2022).

45. Marvin, C. B. & Shohamy, D. Curiosity and reward: Valence predicts choice and information prediction errors enhance learning. J. Exp. Psychol. Gen. 145, 266–272 (2016).

46. Korthouwer, A., Noordberg, D. & Treur, J. Desensitization due to overstimulation: A second-order adaptive network model. In Computational Science – ICCS 2021 (eds Paszynski, M. et al.) Lecture Notes in Computer Science Vol. 12743, 238–249 (Springer, 2021).

47. Goodwin, B. C., Browne, M., Rockloff, M. & Loxton, N. J. Rash impulsivity predicts lower anticipated pleasure response and a preference for the supernormal. Pers. Individ. Dif. 94, 206–210 (2016).

48. Schlund, M. W. et al. The tipping point: Value differences and parallel dorsal–ventral frontal circuits gating human approach–avoidance behavior. Neuroimage 136, 94–105 (2016).

## Methods references

49. Kashdan, T. B. et al. The five-dimensional curiosity scale: capturing the bandwidth of curiosity and identifying four unique subgroups of curious people. J. Res. Pers. 73, 130–149 (2018).

50. Ree, M. J., French, D., MacLeod, C. & Locke, V. Distinguishing cognitive and somatic dimensions of state and trait anxiety: development and validation of the state-trait inventory for cognitive and somatic anxiety (STICSA). Behav. Cogn. Psychother. 36, 313–332 (2008).

51. Lovibond, P. F. & Lovibond, S. H. The structure of negative emotional states: comparison of the Depression Anxiety Stress Scales (DASS) with the Beck Depression and Anxiety Inventories. Behav. Res. Ther. 33, 335–343 (1995).

52. Buhr, K. & Dugas, M. J. The intolerance of uncertainty scale: Psychometric properties of the English version. Behav. Res. Ther. 40, 931–945 (2002).

53. Goodwin, B. C., Browne, M. & Rockloff, M. Measuring preference for supernormal over natural rewards: A two-dimensional anticipatory pleasure scale. Evol. Psychol. 13, 1474704915613914 (2015).

54. Smith, S. M. et al. Advances in functional and structural MR image analysis and implementation as FSL. Neuroimage 23, S208–S219 (2004).

55. Jenkinson, M., Beckmann, C. F., Behrens, T. E. J., Woolrich, M. W. & Smith, S. M. FSL. Neuroimage 62, 782–790 (2012).

56. Andersson, J. L. R., Skare, S. & Ashburner, J. How to correct susceptibility distortions in spin-echo echo-planar images: application to diffusion tensor imaging. Neuroimage 20, 870–888 (2003).

57. Rolls, E. T., Huang, C.-C., Lin, C.-P., Feng, J. & Joliot, M. Automated anatomical labelling atlas 3. Neuroimage 206, 116189 (2020).

58. Penner, A. E., White, E., Stoddard, J. & Gowin, J. L. The neural circuitry of reward during sustained threat. Cogn. Affect. Behav. Neurosci. 22, 134–144 (2022).

59. Etkin, A., Egner, T., Peraza, D. M., Kandel, E. R. & Hirsch, J. Resolving emotional conflict: a role for the rostral anterior cingulate cortex in modulating activity in the amygdala. Neuron 51, 871–882 (2006).

60. Delgado, M. R., Nearing, K. I., LeDoux, J. E. & Phelps, E. A. Neural circuitry underlying the regulation of conditioned fear and its relation to extinction. Neuron 59, 829–838 (2008).

